# Mechanistic evidence of nucleosome engagement in fusion-positive rhabdomyosarcoma

**DOI:** 10.64898/2026.12.07.771990

**Authors:** Chamithi Karunanayake, Hayden Statmore, Ehsan Akbari, Thomas J. Versosky, Yunrong Gao, Zhiyuan Meng, Kevin B. Jamison, Alexi Tallan, Frederic G. Barr, Michael G. Poirier, Li-Chun Tu, Benjamin Z. Stanton

**Author notes:** to whom correspondence should be addressed (B.Z.S.) or (L.C.T.).

## Abstract

Rhabdomyosarcoma (RMS) is a family of pediatric soft tissue cancers. Fusion-Positive RMS (FP-RMS) is an aggressive subtype frequently driven by an in-frame chimera between two master regulatory transcription factors (TFs); the DNA-binding domain of PAX3 is joined to the activator domain of FOXO1, forming PAX3::FOXO1. We sought to understand mechanisms of PAX3::FOXO1’s chromatin invasion, given that this chimera arises from families of TFs that can target nucleosomes. We find that PAX3::FOXO1 can engage mononucleosomes as a pioneer, consistent with recognition of both open and closed chromatin. We integrate synthetic epigenetics, biophysics, and nucleosome spike-in proteomics to investigate pioneer activity of PAX3::FOXO1. Through DNA-Electrophoretic Mobility Shift Assays, we report new evidence of PAX3::FOXO1’s targeting of nucleosome-free regions via high complexity conjoined homeodomain (HD) and paired domain (PD) composite DNA motifs. By preserving naturally occurring post-translational modifications (PTMs) that provide the cellular context, we uncover patterns of the fusion’s PTMs and cooperative factors at the nucleosome interface. Our validation of these findings across multiple model systems, including purified PAX3::FOXO1, iteratively supports these nucleosome engagement mechanisms. Together, we provide new mechanistic insights into how PAX3::FOXO1 engages nucleosomes prior to increased chromatin accessibility.

## INTRODUCTION

An ability for transcription factors (TFs) to alter cell fate potential through engaging closed chromatin is known as pioneering. There have been several definitions in the literature that tend to focus on one or several of the key aspects of this process. While some definitional contexts of pioneering have focused primarily on driving cell fate potential (1–3), epigenetically driven operational definitions tend to focus more on engaging closed chromatin states induced by nucleosomal compaction (4–7). Importantly, there are further nuances in chromatin dynamics, suggesting that even within the most highly repressive regions, at equilibrium, some accessibility or dynamic flexibility may still exist (8–10). As such, key advances in the biophysical characterization of the dynamic site exposure of DNA sequences embedded within nucleosomes (10–13) also inform our conceptual framework for pioneering. The most epigenetically rigorous definitions of pioneering involve a TF’s capacity for nucleosome engagement. However, transient site exposure, or the inherent flexibility and equilibrium dynamics of the epigenome are important considerations. Further, the evolution of biostructural studies has provided increasingly high resolution on how pioneers engage nucleosomes, alone or with cooperativity (4, 14, 15). Together, pioneers can be functionally and epigenetically defined, while we focus on the latter definitional framework.

In fusion-driven pediatric sarcomas, specific patterns of chimeric TFs occur only from within certain families, and not from others. Moreover, genetically simple driving events such as a chromosomal translocation in rare cancers may lead to epigenetically complex cascades. Fusion-positive (FP) rhabdomyosarcoma (RMS) is an aggressive subtype of RMS driven by TF-fusion events, which implicate families of master regulatory pioneers. TFs involved in FP-RMS (PAX3, PAX7) are fundamentally related to both neurogenesis and myogenesis and may be co-opted early in development when these programs are most active, to promote epigenetically defined states reminiscent of both of these tissues. Fusion events between *PAX3* or *PAX7* with the Forkhead TF, *FOXO1,* result in expression of PAX3::FOXO1 or PAX7::FOXO1, and oncogenic epigenetic and transcriptional states in FP-RMS (16–19). We hypothesized that the major TF-fusion PAX3::FOXO1 catalyzes neomorphic pioneering events that shape the FP-RMS epigenetic landscape. Our previous studies have revealed that PAX3::FOXO1 binds at the edges of H3K9me3 domains prior to inducing local accessibility (19, 20), an epigenetic targeting phenotype which is closely mirrored by PAX3 and PAX7 (21–25). The translocation partner FOXO1 has a disordered region preserved in the PAX3::FOXO1 fusion along with a small portion of the Forkhead DNA-binding domain that is partially preserved in the fusion context. FOXO1 is known to engage histone H3/H4 tetramers through its disordered C-terminal domain (26). Thus, the monomeric TFs giving rise to the major TF-chimera in FP-RMS are associated with targeting nucleosomal chromatin regions. Mirroring this, our previous chromatin architectural studies have revealed evidence that PAX3::FOXO1 chromatin binding sites reside within both active A compartments and epigenetically less active B compartments (27). While much remains to be investigated in the context of how PAX3::FOXO1 retargets chromatin remodelers (18, 28, 29), we focused our investigations on examining how this fusion engages chromatin to shape the epigenome during early steps in epigenetic reorganization. We asked whether PAX3:FOXO1 has pioneering activity that occurs as an early epigenetic event through targeting binding sites including surfaces within the nucleosome.

We sought to develop a system that preserved any pre-existing post-translational modifications (PTMs) on PAX3::FOXO1 by inducing its expression in mammalian cells and purifying nuclear extracts from cell fractionations. We noted that in our genome-wide mapping studies, PAX3::FOXO1 binds DNA through combinations of paired domain (PD), homeobox domain (HD), or high complexity composite PD-HD motifs (17, 19). We examined our central question of how nucleosome engagement occurs in RMS through construction of synthetic nucleosomes containing these motifs along with strong 601 positioning sequences (30–32). We also developed a nucleosome spike-in proteomics platform that captures extensive information relating to the nucleosome engagement of PAX3::FOXO1, including digital readouts of peptide enrichments for cooperative factors and PTM states. Using this platform, we detected that PAX3::FOXO1 engages with each of the core histones of the nucleosomes. Our DNA binding assays indicated that PAX3::FOXO1 favors the high-complexity PD-HD motif to engage free DNA, likely mirroring nucleosome-free regions. We reasoned that PAX3::FOXO1’s nucleosome engagement is likely dictated by multiple factors. We dissected PTMs present in PAX3::FOXO1 and the cooperative factor involvement during the PAX3::FOXO1 nucleosomal engagement. Our data indicated that cooperative transcription factors or subpopulations of PAX3::FOXO1 with specific PTMs may lead PAX3::FOXO1 to bind to nucleosomes, even without a PAX3::FOXO1-specific DNA binding motif. We also compared native PAX3::FOXO1 from nuclear extracts with purified PAX3::FOXO1 in key validation experiments. During our in-gel FRET comparisons between PAX3::FOXO1 and Cbf1, a classical epigenetically defined pioneer, we observed that PAX3::FOXO1 does not cause a significant conformational shift in nucleosomes. Our studies herein represent biophysical and biochemical examinations of the sequence-specific constraints of nucleosome engagement and conformational stability of nucleosomes during targeting by PAX3::FOXO1 in FP-RMS. Our investigations illuminate key epigenetic steps preceding the genomic accessibility driven by PAX3::FOXO1, and will lead to investigations to characterize the structural determinants of its interaction networks and epigenetic consequences.

## MATERIALS AND METHODS

### Cell culture

Human myoblast cells (Dbt) containing a doxycycline-inducible promoter for PAX3::FOXO1 (iP3F) construct and a control parental Dbt cell line with an empty vector as the control cell line were used (33). Dbt iP3F cells were grown as adherent cells using Dbt media, composed of Ham’s/F10 media (ThermoFisher, 11550043) that is supplemented with creatine (Sigma, C3630-100G), FBS (R&D Systems, S12450), sodium pyruvate (ThermoFisher, 11360070), uridine (Sigma, U6381-5G) and penicillin/streptomycin (Gibco 15-140-148). Once the Dbt iP3F cells reached 60-70% confluency, cells were treated with 250 ng/mL doxycycline (Sigma, D9891) in Dbt media for 24 hours. Then media was aspirated followed by a PBS wash and then cells were detached from the tissue culture dishes by treatment with 0.25% Trypsin for five minutes followed by resuspension of cells in Dbt media. Cells were collected by a brief centrifugation at 300 RCF for five minutes. Cell numbers were counted using a LUNA automated cell counter (Logos BioSystem, L10001). Cells were washed again with ice-cold PBS supplemented with protease inhibitors (Active Motif 37491) followed by another brief centrifugation to pellet them. PBS was discarded and cells were flash frozen and stored in −80 °C until retrieval.

### Cell fractionation

The unfixed Dbt cell pellet retrieved from −80 °C was subjected to cell fractionation following our cell fractionation protocol (19). Total protein content in collected cytoplasmic, soluble nuclear, and soluble chromatin fractions was determined using Qubit broad range protein assay (Invitrogen A50688). Immunoblotting using C-terminal FOXO1 primary antibody (Cell Signaling, 2880S) was conducted as explained previously (19, 34). Soluble nuclear fraction was used as the PAX3::FOXO1 expression source for the Electrophoretic Mobility Shift Assays. These fractions were flash frozen and stored at −80 °C until retrieval. Each set of experiments was standardized across replicates based on a uniform concentration of total protein in the soluble nuclear fraction.

### Coimmunoprecipitation coupled to LC-MS/MS (CoIP-MS)

Soluble nuclear fractions (0.5 µg) of iP3F cells treated with 250 ng/mL doxycycline for 24 hours were incubated with the C-terminal FOXO1 antibody diluted in 500 µL of fractionation buffer B overnight at 4 °C with end-to-end rotation. 50 µL of Protein A beads were washed once with 1mL of buffer B, and then beads were added and incubated overnight at 4 °C. On the following day, the beads were recovered and washed 3 times using wash buffer (1 mM Tris HCl, 1 mM EDTA, 0.1% NP-40, 500 mM NaCl, 1 mM DTT, 5% glycerol) supplemented with the protease inhibitor (Active Motif 37491). Beads were switched into pulldown buffer (10 mM Tris-HCl [pH 7.5], 1 mM MgCl2, 10 mM ZnCl2, 1 mM DTT, 50 mM KCl, 5% Glycerol, 0.1% NP-40). The nucleosome preparation (50 ng) was added to each spike-in sample and incubated for four hours at 4 °C. Beads were isolated on a magnetic rack and washed two times with ice-cold SNAP buffer (20 mM HEPES, 150 mM NaCl, 0.2 mM EDTA, 10% glycerol, 0.1% NP-40) and two more times with ice-cold SNAP buffer without NP-40 (20 mM HEPES, 150 mM NaCl, 0.2 mM EDTA, 10% glycerol). Finally, beads were recovered in 100 µL of molecular biology grade water and were either processed directly or briefly stored at −20 °C before proceeding to on bead digestion for LC-MS/MS.

### CoIP-MS data acquisition and analysis

#### On bead Digestion

Proteins bound to Protein A magnetic beads were washed 3 times with 50 mM Ammonium Bicarbonate, retaining the final wash. Proteins were reduced with 5 µL of 10 mg/mL DTT (Dithiothreitol) at 65 °C for 15 minutes followed by alkylation with 5 µL of 30 mg/mL IAA (Iodoacetamide) in the dark for 30 minutes. Lastly, Sequencing Grade Trypsin (500 ng, Promega) was added, and the sample was digested overnight at 37 °C. The following day, the reaction was quenched by adding 10% formic acid to 1% (v/v). Samples were queued for LC-MS/MS.

#### LC-MS/MS on Eclipse

Nano-liquid chromatography-nanospray tandem mass spectrometry (Nano-LC/MS/MS) for protein identification was performed on a Thermo Scientific orbitrap Eclipse mass spectrometer. Samples (1 µg) were separated on an EASY-Spray nano column (Pepmap RSLC, C18 3 µm 100A, 75 µm× 250 mm Thermo Scientific) using a 2D RSLC HPLC system from Thermo Scientific. Each sample was injected into the µ-Precolumn Cartridge (Thermo Scientific) and desalted with 0.1% formic acid in water for five minutes. The injector port was then switched to inject and the peptides were eluted off the trap onto the column. Mobile phase A was 0.1% formic acid in water while acetonitrile (with 0.1% formic acid) was used as mobile phase B. Flow rate was set at 300 nL/min. Mobile phase B was increased from 2% to 16% after 105 minutes and then increased to 25% for 10 minutes and to 85% for 1 minute followed by another 4 minutes at 95% before being brought back quickly to 2% for 1 minute. The column was equilibrated at 2% of mobile phase B (or 98% A) for 15 minutes before the next sample injection.

MS/MS data was acquired with a spray voltage of 1.95 KV and a capillary temperature of 305 °C is used. The scan sequence of the mass spectrometer was based on the following preview mode data dependent TopSpeed method. The analysis was programmed for a full scan recorded between *m/z* 375-1500 and a MS/MS scan to generate product ion spectra to determine amino acid sequence in consecutive scans starting from the most abundant peaks in the spectrum in the next 3 seconds. To achieve high mass accuracy MS determination, the full scan was performed at FT mode and the resolution was set at 120,000 with internal mass calibration. Three compensation voltages (cv = −40, −60 and −80 V) were used for sample acquisition. The AGC Target ion number for FT full scan was set at 4 × 10^5^ ions, maximum ion injection time was set as “Auto” and micro scan number was set at 1. MSn was performed using HCD in orbitrap mode to ensure the good mass accuracy of PTM modifications. The HCD collision energy was set at 30%. The AGC Target ion number for ion trap MSn scan was set at 1.0 × 10^4^ ions, maximum ion injection time was set at “Auto” and micro scan number was set at 1. Dynamic exclusion is enabled with a repeat count of 1 within 20 seconds and a low mass width and high mass width of 10 ppm.

#### DDA Data Analysis with Fragpipe loaded into Scaffold DDA

Samples were searched using MSFragger within the Fragpipe Graphical User Interface against the *Homo sapiens* Uniprot database. A precursor mass tolerance of ± 10 ppm was used along with a fragment mass tolerance of ± 20 ppm. For all samples, Carbamidomethylation of cysteine (+57.01246 Da) was set as a static modification and methionine oxidation (+15.9949 Da), N-terminal acetylation (42.0106 Da), pyroglutamine at the N-terminus (−17.0265 Da), and water loss of glutamate at the N-terminus (−18.0106 Da) were set as variable modifications. Percolator was used for PSM validation and ProteinProphet was enabled for protein summarization to a 1% False Discovery Rate (FDR). Label Free Quantification was performed using IonQuant with match between runs enabled at a 1% FDR. Output results from Fragpipe were visualized and analyzed using ScaffoldDDA software (https://www.proteomesoftware.com/products/scaffold-dda). Only unique peptides were used for the analysis and all proteins quantified contained two or more unique peptides. Target protein FDR was set to 0.1% FDR and 0.1% target peptide FDR was used as threshold in ScaffoldDDA. Statistical analysis of samples was conducted by performing an ANOVA/ t-test. Total Spectral Counts were used for the quantification and data visualization purposes.

### AlphaFold modeling of PAX3::FOXO1 complexes with DNA and mononucleosomes

PAX3::FOXO1 (AAC50053.1) amino acid sequences were input into AlphaFold3 server (https://alphafoldserver.com/) to model PAX3::FOXO1. DNA-PAX3::FOXO1 interactions were modeled with short 30 bp double-stranded (ds) DNA containing the PD-HD DNA motif CCGTGACTAATT along with PAX3::FOXO1. To model PAX3::FOXO1 nucleosome interactions, 147bp ds DNA containing the CCGTGACTAATT PD-HD motif in the P3 position was used along with two copies of Histone H2A (NP_066408.1), H2B (AAN59962.1), H3 (AAN39284.1) and H4 (NP_003486.1). Each input was modeled with 10 seed cycles for each of the models. Generated models were retrieved and annotated using the PyMol 3.0.4 software.

### Construction and purification of full length PAX3::FOXO1

The PAX3::FOXO1 sequence was inserted into the mammalian expression vector pEG BacMam (Addgene #160451) using the BstBI and SphI restriction sites. To enhance His-tag affinity, an additional 12xHis tag with a TEV cleavage site was synthesized and added to the C-terminus of the fusion protein using the two HindIII sites, generating the pEG-BacMam-PAX3::FOXO1-12xHis construct. The sequence of this construct was confirmed by whole plasmid sequencing. For protein expression, FreeStyle 293-F cells were cultured in 200 mL of FreeStyle 293 Expression Medium in a Thermo Scientific Reach-In CO2 Incubator at 37 °C and 5% CO2. At a density of 2 × 10^6^ cells/mL, the cells were transfected with 200 µg of pEG-BacMam-PAX3::FOXO1-12xHis plasmid and 400 µg of PEI and then placed back into the incubator. At 48 hours post transfection, cells were harvested by centrifugation at 300 RCF for five minutes at 4 °C using an Eppendorf 5810R Refrigerated Centrifuge equipped with an Eppendorf A-4-81 swing-bucket rotor.

The cell pellet was resuspended in lysis buffer containing 20 mM Tris (pH 8.0), 500 mM NaCl, 5 mM imidazole, and 5% glycerol. Cells were lysed using a Dounce homogenizer, and the lysate was clarified by centrifugation at 20,000 RCF for 40 minutes at 4 °C using a Beckman Optima XE ultracentrifuge equipped with a Type 45 Ti rotor. The clarified supernatant was applied to cOmplete His-Tag Purification Resin (Roche) pre-equilibrated with lysis buffer. DNase I-XT (100 units, New England Biolabs) was added to the column, followed by incubation at room temperature for one hour. The column was washed sequentially with buffer containing 20 mM Tris (pH 8.0), 500 mM NaCl, 5% glycerol, and 10 mM imidazole, followed by the same buffer containing 20 mM imidazole. Bound protein was eluted with 20 mM Tris (pH 8.0), 500 mM NaCl, 200 mM imidazole, and 5% glycerol. Fractions containing PAX3::FOXO1 were pooled and concentrated using a centrifugal concentrator with a 50-kDa molecular weight cutoff. The concentrated protein was further purified by size-exclusion chromatography using a Superose 6 Increase 10/300 GL column (Cytiva) equilibrated with 50 mM Tris (pH 8.0), 250 mM NaCl, and 5% glycerol. Chromatography was performed on an ÄKTA go system (Cytiva) at a flow rate of 0.5 mL/min. Fractions containing PAX3::FOXO1 were analyzed by SDS–PAGE, pooled, and concentrated. Purified PAX3::FOXO1 aliquots were flash-frozen and stored at −80 °C until retrieval.

### DNA Oligonucleotides

In **Table 1**, we list the 30 bp DNA oligonucleotides used in DNA gel shift assays. The forward strands containing a 5’ Cy5 fluorophore and the respective complementary strands without the fluorophore were ordered from IDT and annealed following the manufacturer’s instructions according to the melting temperature of each oligonucleotide. The annealing buffer used was 10 mM Tris-HCl, 50 mM NaCl, 1mM EDTA (pH 8.0). The final concentration of annealed oligonucleotides was estimated using 1× ds DNA Qubit assay (Invitrogen Q33230).

**Table 1.**
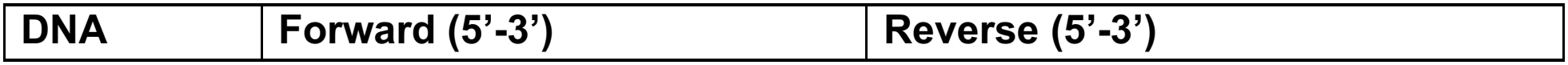
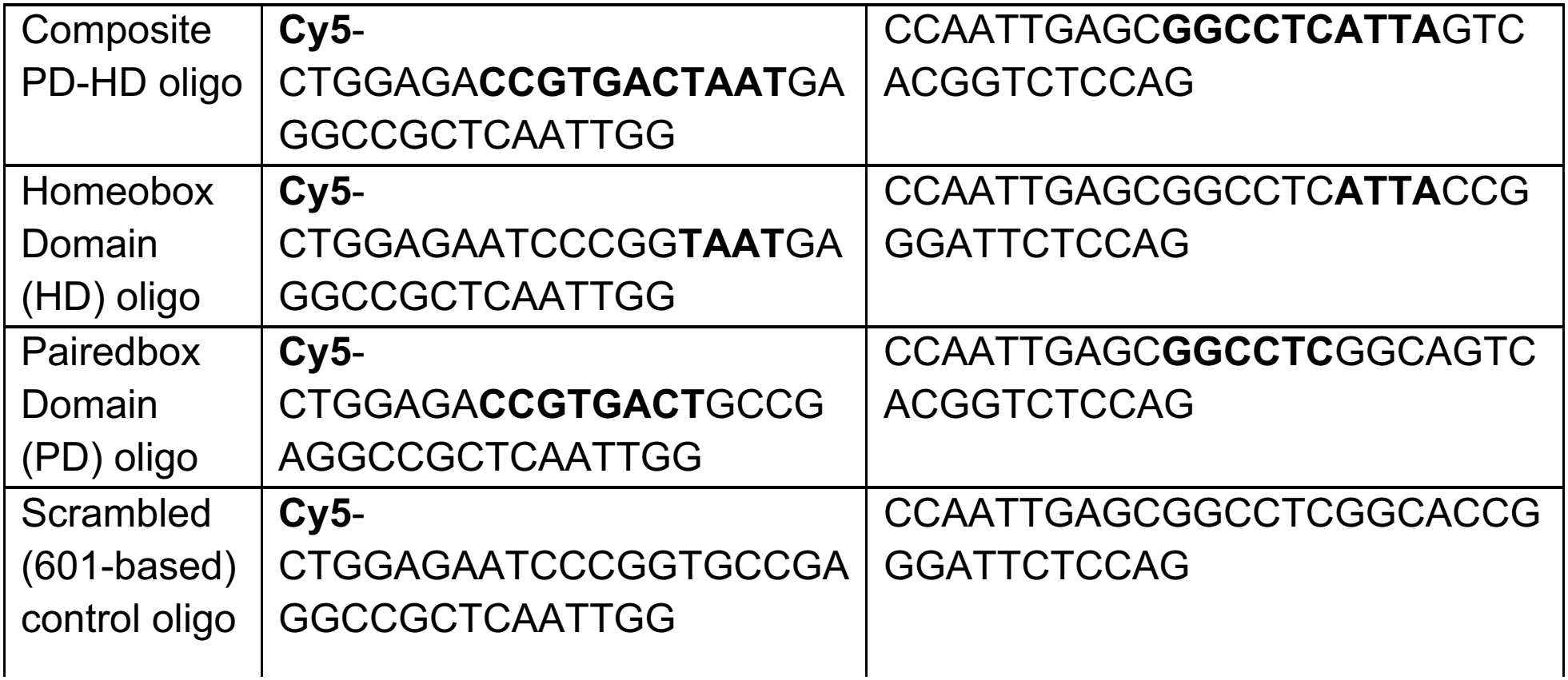
DNA Oligonucleotides used for electrophoretic mobility shift assays. Specific motifs are noted in bold font.

### Customized nucleosomal DNA preparation

In **Table 2**, we list customized nucleosomal DNA primers with various motifs of interest used in PCR reactions with the Widom 601 plasmid (30, 35, 36), based on the original constructs (31, 37). The DNA for nucleosome reconstitution was amplified with Pfu polymerase using the primers listed below. Following bulk PCR amplifications, the DNA was HPLC purified using HPLC anion exchange chromatography with a Gen-Pak Fax 4.6×100 mm column (Waters).

**Table 2.**
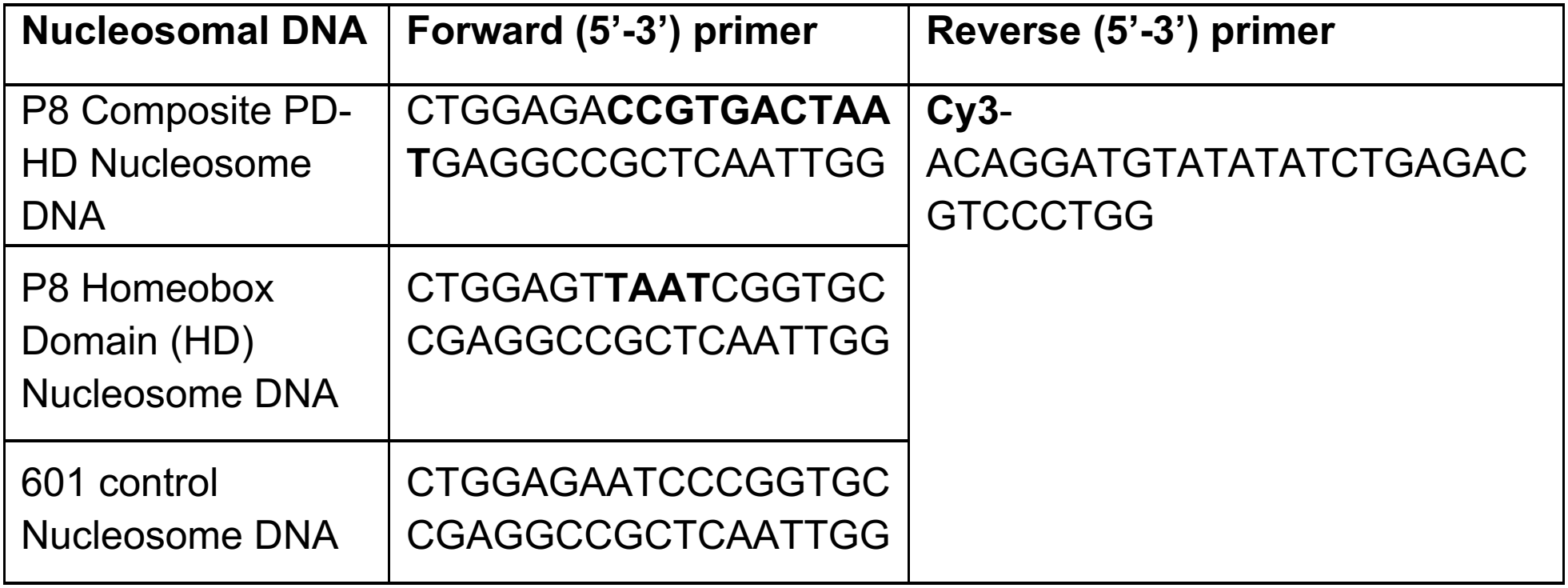
DNA primers used to generate mononucleosomes for electrophoretic mobility shift assays, with positional insertion of the motifs 8 bp (P8) into the entry site of 147bp long 601 sequence.

### Histone preparation

Human recombinant histones H2A (K119C), H2B, H3 (C110A) and H4 were purchased from the Histone Source at Colorado State University. The histones were resuspended separately in unfolding buffer (20 mM Tris-HCl [pH7.4], 7 M Guanidinium, 1 mM DTT), and the unfolded histones were mixed at 1:1.2 mass ratio between H3(C110A):H4 tetramer and H2A(K119C):H2B heterodimer. The histone mixture was successfully folded into histone octamer and excess heterodimer after overnight double dialysis into octamer refolding buffer (20 mM Tris-HCl [pH 7.4], 1 mM EDTA, 2 M NaCl, and 5 mM 2-Mercaptoethanol) and purified using FPLC liquid chromatography with a Superdex 200 Increase 10/300 GL gel-filtration column (GE Healthcare) as described previously (30).

### Customized nucleosome reconstitution

Customized nucleosomes were reconstituted by overnight double salt dialysis of Cy3 labeled purified customized nucleosomal DNA mixed with purified Cy5-labeled histone octamer as previously described (30). Reconstituted nucleosomes were purified by centrifugation in 5-30% sucrose gradients on an Optima L-90 K Ultracentrifuge (Beckman Coulter) with a SW-41 rotor. Sucrose fractions containing nucleosomes were identified based on the migration and the fluorophore signal on native polyacrylamide gel electrophoresis against free DNA. The fractions were concentrated and stored in 0.5× TE (10 mM Tris-HCl pH 8.0, 1 mM EDTA) containing 20% glycerol at −80 °C for long-term storage.

### Electrophoretic Mobility Shift Assay (EMSA) with DNA/mononucleosomes

Soluble nuclear fractions of Dbt cells were diluted in DNA-binding buffer (10 mM Tris-HCl [pH7.5], 1 mM MgCl2, 10 mM ZnCl2, 1 mM DTT, 10 mM KCl, 0.5 mg/mL BSA, 5% Glycerol) with up to 25 µg of total protein. Then each binding reaction was pre-cleared using 50 ng/ml of poly dI-dC DNA (Invitrogen 20148E) at room temperature for 15 minutes. 0.2-0.5 nM custom oligonucleotide/nucleosomes listed above were mixed and incubated at room temperature for 15 minutes. Free and bound DNA were separated on 6% non-denaturing DNA retardation gels (Invitrogen EC6365BOX) run in 0.5× Novax Tris–borate–EDTA (Invitrogen LC6675) buffer under constant voltage of 100 V at 4 °C. Gels were pre-run for 15 minutes at 100V. For nucleosome-EMSAs, the gel electrophoresis was conducted for 2.5 hours whereas DNA EMSAs needed only 1.5 hours to ensure proper separation. DNA-EMSAs were visualized using a BioRad ChemiDoC MP imager with Cy5 fluorescence (excitation at 633 nm and emission filter 670nm) in “auto optimal” setting. For EMSAs with nucleosomes we obtained images for Cy3 fluorescence corresponding to DNA and Cy5 fluorescence corresponding to histones using Amersham Typhoon imager. Composite images were generated by the image J software by showing both channels on the same image for nucleosome-EMSAs. Further, Image J software was used to adjust contrast and brightness of images when high contrast image generation was required.

For cross-cell model comparison, RH4, RH30 and SMS-CTR cell lines were grown to confluence and cell pellets were collected similarly to the Dbt inducible system. Cells were processed using our cell fractionation protocol followed by quantification using the Qubit BR protein kit. DNA-EMSA and nucleosome-EMSAs were conducted similarly as well.

### Quantification of EMSA images and analysis

Raw images were used for the analysis. TIFF files were opened in ImageJ and processed using the embedded gel analysis tool. Lanes were demarcated and the band intensity was plotted. Unbound and bound fractions were marked on the plot and the area under each curve was calculated using Image J label peak function. Fraction bound was calculated for each template using Excel, by dividing the shifted intensity by total intensity of unshifted and shifted populations, and plotted against the total protein concentration using Graphpad prism 8.

### Super-shift EMSA with DNA/mononucleosomes

EMSA setup with pre-clearing and addition of oligonucleotides or nucleosomes were conducted as described previously. Finally, C-terminal FOXO1 antibody (∼2 µg, Cell Signaling 2880S) was added and the mixture was incubated for 15 minutes at room temperature followed by the gel electrophoresis as described above.

### Post-EMSA western blots (WEMSA)

Immediately after imaging, EMSA gels were transferred to a nitrocellulose membrane at 40V for one hour at 4 °C using Bio-Rad Mini transblot wet-transfer module. The membrane was fixed by submersion in 5% acetic acid for 15 minutes at room temperature with gentle rocking. The membrane was washed for 10 minutes until acetic acid was completely removed. The membranes were blocked with 5% non-fat dry milk in 1× TBS containing 0.1% Tween (TBST) overnight at 4°C with the FOXO1 primary antibody followed by three (5 minute each) with TBST. HRP conjugated anti rabbit goat secondary antibody was incubated in 5% non-fat dry milk in TBST for 1 hour at room temperature with gentle rocking followed by three washes with TBST (5 minutes each). Thermofisher Pico chemiluminescence reagent (Thermofisher 34577) was prepared and incubated for 5 minutes at room temperature upon gentle rocking. The membrane was imaged for chemiluminescence using a BioRad ChemiDoC MP imager. A composite image was obtained by combining images for Cy5 and chemiluminescence to incorporate Cy5 and chemiluminescence from PAX3::FOXO1 signal in the same membrane.

### In-gel FRET nucleosomes

Bulk PCR amplification of the desired templates was conducted as explained above using the primers (IDT) listed in **Table 3** followed by the nucleosome reconstitution.

**Table 3.**
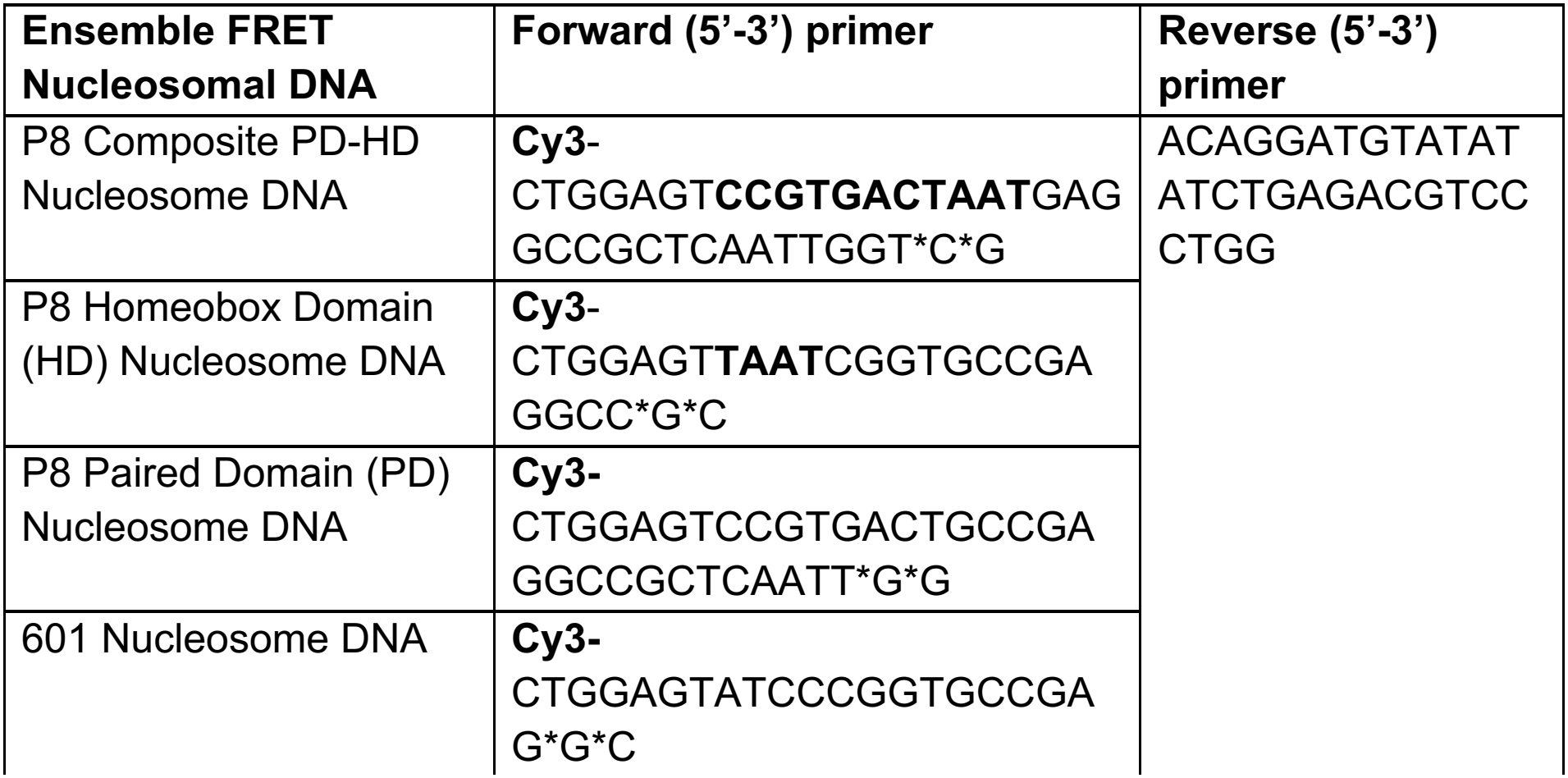
DNA primers used to generate FRET-competent mononucleosomes with positional insertion of the motifs 8 bp into the entry site (P8). *denotes the phosphorothioated DNA bases.

### In-gel FRET data acquisition and analysis

Nucleosome-EMSA conducted with the In-gel FRET compatible nucleosomes described above, was imaged using the Typhoon imager with the 540 nm excitation laser (SHG 532) and the 650 nm emission filter (Cy5 670BP30) to capture indirect excitation of Cy5 through the energy transfer from Cy3 excitation. The acquired “FRET” image as well as Cy3 image were processed through MATLAB. Each image was read and converted into an array of strings. Dividing the array corresponding to the FRET image by the addition of arrays generated for Cy3 and FRET images resulted in an array corresponding to the spatially resolved FRET efficiency in each pixel in the final image. This image was displayed as a heatmap to show the FRET efficiency of each lane.

## RESULTS

### Determining PAX3::FOXO1 interactomes with nucleosomes

Nucleosomes are the building blocks of chromatin (48), highly conserved and present across eukaryotic organisms (49). In our previous work establishing the PAX3::FOXO1 proximity based (BioID) interactome, in addition to uncovering key interactions with ATP-dependent chromatin remodelers, we found evidence of PAX3::FOXO1’s interactions with each of the core histones found within nucleosomes (18). These interactome data hinted at PAX3::FOXO1’s pioneer-like function, suggesting similarities to the other pioneers like FOXA1 and GATA4 that can engage core histones within nucleosomes (14). To investigate mechanisms of chromatin targeting and epigenetically defined pioneer function in depth, we prepared unmodified mono-nucleosomes without linkers. To generate control nucleosomes, we started with the 147 bp well-studied tight nucleosome 601 positioning sequence (NPS) (38–40) and conducted site-directed mutagenesis to remove the homeobox motif found at position 103-106 of the 601 sequence (**Figure 1A**, mutated 601 sequence, T at position 104 mutated to C). We selected three DNA motifs of interest that were highly enriched in our prior PAX3::FOXO1-genome binding datasets (17, 19, 34, 38) including the Paired Domain (PD) motif, Homeobox Domain (HD) motif, and the conjoined PD-HD motif termed the “composite” motif. We categorized the HD and PD motifs as low-complexity motifs, and the composite motif as a high-complexity motif. We introduced these three motifs at a position 8 bases within the entry site (P8) of the 601-positioned nucleosomes without linker DNA (**Figure 1A**).

**Figure 1.**
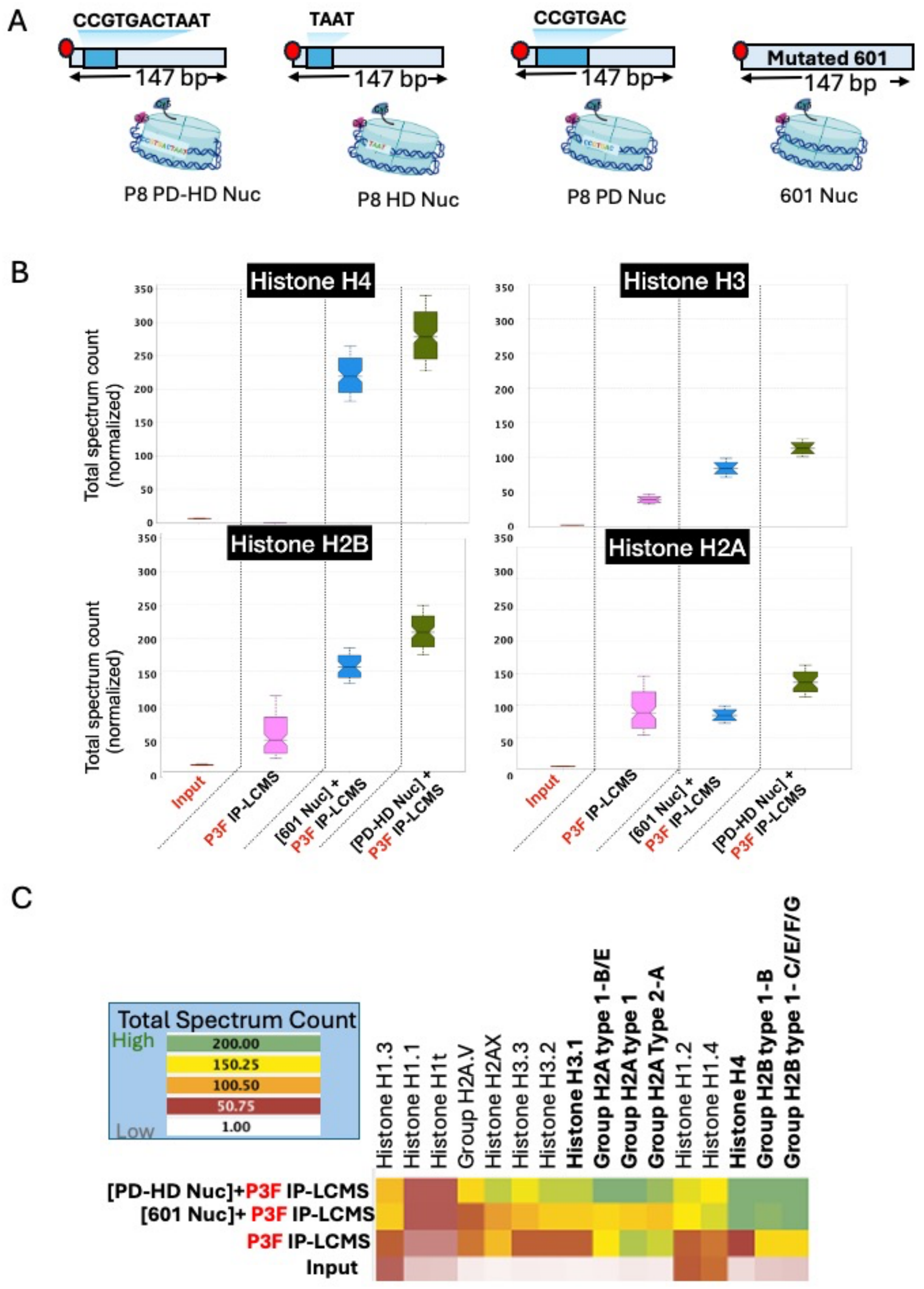
PAX3::FOXO1 engages with core histones. **(A)** Custom linkerless mononucleosome designs with motifs inserted 8 DNA base pairs inside the entry site (P8 nucleosomes) used for binding assays and fluorophore positioning. Red circle indicates the Cy3 fluorophore positioning on the 3’ end of the DNA whereas Cy5 (green circle) is located on histone H2A. Motifs within each nucleosome are annotated to reflect the respective DNA sequence. Nucleosomes are based on the 147 bp 601 positioning DNA. The control nucleosome without a PAX3::FOXO1 specific motif is labeled as “601 nucleosome” containing mutated 601 sequence without the cryptic HD motif **(B)** Total spectrum counts for core histones in the input soluble nuclear fraction (input), P3F co-IP (P3F IP-LCMS), PD-HD nucleosome spiked in CoIP ([PD-HD Nuc] + P3F IP-LCMS) and the 601 nucleosome spiked in CoIPs ([601 nuc] + P3F IP-LCMS). Each sample is normalized against the input sample. Core histones are one hundred to two hundred-fold enriched in both nucleosome spike-in CoIPs **(C)** Heatmaps of relative enrichment for classes of histones. Color legend for the total spectrum count is shown on the top left corner. Sample IDs are the same as figure 1B. Histone classes H2A, H2B, H3.1 and H4 signals are predominantly enriched in nucleosome spiked-in CoIP samples. Classes of Histone H1 are also enriched in spike-in samples.

Existing X-ray crystallography structures for the PAX3 wild-type (WT) Homeodomain (PDB:3CMY) and the PAX6 WT Paired Domain (PDB:6PAX), and AlphaFold modeling (**Supplementary Figure S1A**) further informed our nucleosome design strategy. Based on these models we ensured that each of the motifs was strategically placed on solvent-exposed nucleic acid surfaces within our mononucleosomes and had minimal steric hindrance for engagement with PAX3::FOXO1. Previous studies have shown that the PAX-family TFs PAX3 and PAX7 initially bind to inaccessible closed chromatin regions (21, 23) while FOXO1 binds to unmodified nucleosomes (26). Additionally, PAX3::FOXO1 binds adjacent to H3K9me3 domains prior to H3K27-acetylation steps (18, 19, 39). Therefore, we used unmodified nucleosomes as model systems for initial chromatin targeting substrates.

Given our repeated approaches over several years to purify PAX3::FOXO1, we noted its partial retention in the insoluble fractions during cellular fractionation from mammalian cells (19) (**Supplementary Figure S1B**) and general insolubility during bacterial protein preparations. We hypothesized that these challenges arise from unstructured or disordered regions within the FOXO1 activator domain which may contribute to its intrinsic biophysical properties (26, 39), or from potential PTMs within the fusion that may be required for increased solubility (40). We generated an AlphaFold model for PAX3::FOXO1 (**Supplementary Figure S1C**), which indicated a predominantly unstructured nature of PAX3::FOXO1 while reproducing secondary structural features of PAX3 WT and FOXO1 WT DNA-binding domains observed in previous experimental structures. Specifically, the model depicted the classical two helix-turn-helix subdomains, containing three alpha helices formed by the PAX3 Paired Domain and three helices formed by the PAX3 Homeodomain, which resembles available PAX-family DNA-binding domain structures. Moreover, the partial winged helix domain retained in the fusion showed beta sheet structures resembling existing FOXO1 crystal structures (PDB:3CO6). For our experiments, we utilized human myoblast Dbt cells, containing a construct consisting of a doxycycline-inducible promoter controlling PAX3::FOXO1 expression (19, 33, 34). We reasoned that this system preserves the presence of PTMs on PAX3::FOXO1 that may occur in mammalian cells to increase its solubility, as well as cooperativity with secondary TFs. We harvested nuclear extracts from our inducible Dbt iP3F RMS cell models (19) using a mid-range doxycycline concentration (250 ng/mL) (34) to induce PAX3::FOXO1, and observed PAX3::FOXO1 protein partitioning into the soluble nuclear fraction as well as the insoluble fractions (19) (**Supplementary Figure S1B**).

We next sought to develop a spike-in nucleosome proteomics approach to examine how native PAX3::FOXO1, derived from the soluble nuclear fraction, engaged our mononucleosomes. We anticipated that our approach would reveal how nucleosomes might provide scaffolding for interaction networks centered around PAX3::FOXO1 with its native PTMs, and provide a versatile platform for nucleosome proteomics from RMS. We immunoprecipitated the fusion from the soluble nuclear extracts with our general strategy for PAX3::FOXO1 chromatin IPs (17, 19, 34, 41) and spiked-in mononucleosomes containing the PD-HD ([PD-HD Nuc] + P3F IP-LCMS), or the 601 control ([601 Nuc] + P3F IP-LCMS), respectively. We also included negative controls (without nucleosome spike-in P3F IP-LCMS) and inputs (without immunoprecipitation) (**Supplementary Figure S1D**). We observed that our nucleosome spike-in samples clustered separately from the input samples, indicating the enrichment of a subset of interacting proteins specific to PAX3::FOXO1’s nucleosome engagement (**Supplementary Figure S1D**). We generated high-depth proteomic biological replicates for each condition and compared normalized peptide spectrum counts across samples (**Figure 1B,C**). We found evidence for PAX3::FOXO1’s engagement of the core histones H4 (200- to 300-fold enrichment), H3 (50- to 100-fold enrichment), H2A (50- to 100-fold enrichment) and H2B (150- to 200-fold enrichment) with high enrichments for each of the core histones within the composite PD-HD nucleosome condition (**Figure 1B**).

We further evaluated the evidence for binding across the spectrum of histones and variants. We observed that some histones may have been present at background levels in our nuclear extracts. Using the input samples we could quantify and normalize these counts. The vast majority of peptide spectrum counts for histone H2A, H3, H4, and H2B in our IP-LCMS data originated from our spike-in nucleosomes (**Figure 1C**) while some enrichment of certain variants (H2A and H2B) was observed in PAX3::FOXO1 IP (P3F IP-LCMS) without spike-in (**Figure 1B,C**). We also noted that due to high sequence similarity among variants for histone H3, H2A and H2B, peptide spectra matches were mapped to a variety of histone variants, which may have caused an apparent dilution in binding intensity to these core histones relative to others within the nucleosomes (**Figure 1B,C**). In comparison, PD-HD nucleosome spike-in co-immunoprecipitation (Co-IP) showed relatively higher enrichment of core histones than with the 601 control nucleosome spike-in (**Figure 1B,C**). Intriguingly, we also noticed about a hundred-fold enrichment of histone H1 variants in our nucleosome spike-in samples in comparison to the input, indicating possible mechanistic involvement of histone H1 in PAX3::FOXO1’s chromatin engagement. We then proceeded with a series of experiments using EMSAs with PAX3::FOXO1 nuclear extracts from Dbt cells and other RMS cell models to understand the mechanisms of PAX3::FOXO1 core histone engagement.

### PAX3::FOXO1 favors the composite PD-HD motif for equilibrium binding of DNA

We were inspired by classical EMSAs using isolated nuclear extracts to mechanistically examine DNA binding of unstructured nuclear proteins containing intrinsically disordered regions (e.g., Nuclear Factor of Activated T cells, NFAT-1) (42, 43). The advantages of conducting EMSAs using isolated nuclear extracts (**Supplementary Figure S1E**) include preservation of any pre-existing PTMs that might augment PAX3::FOXO1’s intrinsic stability, controlling for proper protein folding which would occur in its native environment, and avoiding any refolding steps occurring during purification or buffer exchange with harsh conditions (44). Further, the native nuclear protein milieu may play key roles in serving as a source of cooperative secondary TFs and providing built-in competitive controls for DNA motif selection. To deploy EMSA assays to understand how PAX3::FOXO1 engages specific DNA motifs embedded within chromatin, we first examined how this fusion TF engages motifs in free DNA.

Our cellular fractionation approach (19) enriches the soluble nuclear fraction (**Supplementary Figure S1B,E**) and reduces cytoplasmic and insoluble protein content in our EMSAs. We first confirmed that the soluble nuclear fraction from Dbt iP3F cells has the highest PAX3::FOXO1 in soluble form (**Supplementary Figure S1B**, right panel). As a side-by-side control, we utilized parental Dbt cells, which are transduced with the empty vector, and confirmed that PAX3::FOXO1 was not observed in the parental Dbt cell nuclear extracts (**Supplementary Figure S1B**, left). For our integrated studies on nucleosome engagement with specifically defined DNA motifs (nucleosome-EMSAs) and our DNA binding assays (DNA-EMSAs), we are showing the data from soluble nuclear extracts collected after 24 hours of doxycycline induction of PAX3::FOXO1, which we refer to as “PAX3::FOXO1-induced extracts”.

Our AlphaFold model (**Supplementary Figure S2A**) with the PD-HD oligonucleotide suggested PAX3::FOXO1’s domain-specific engagement. Parts of the Paired Domain and Homeodomain engage the PD-HD motif through the major groove of the DNA. Using parental Dbt nuclear extracts as controls, we confirmed that the EMSA shifts for our motifs of interest are only observed in extracts from the induced Dbt iP3F cells (**Supplementary Figure S2B-E**). Comparably, our DNA-EMSAs for the composite PD-HD oligonucleotide indicated strong binding with multiple intense, distinct high-molecular weight shifts (**Figure 2A, Supplementary S2B**) whereas a single high-molecular weight shift was observed for HD motifs (**Figure 2B, Supplementary Figure S2C**). For both PD-HD and HD motifs, several low-intensity low-molecular weight shifts were also observed. Minimal shifts at our detection limit were observed with DNA containing the PD motif (**Figure 2C and Supplementary Figure S2D**). Control 601 DNA that does not contain motifs (**Figure 2D, Supplementary Figure S2E**) (19) showed traceable background shifts that are mostly consistent across all the DNA-EMSAs indicating a low level of non-specific binding in our system. The quantification of these shifts for the respective DNA motifs and controls revealed that PAX3::FOXO1 favorably binds to the composite motif (**Figure 2E**).

**Figure 2.**
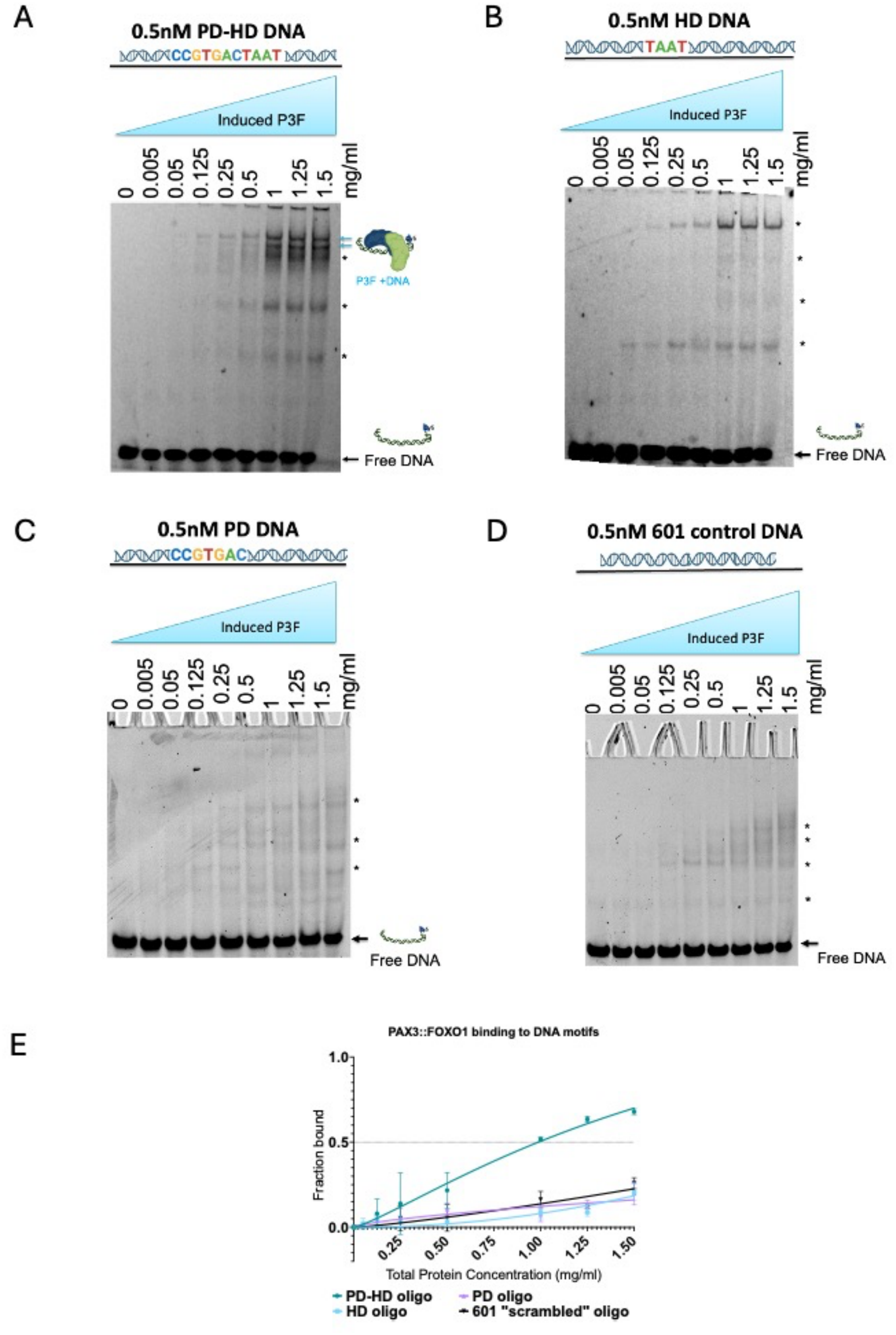
PAX3::FOXO1 DNA binding favors PD-HD composite motifs. **(A-D**) Shown are electrophoretic mobility shift assays (EMSAs) using 15 µg of total protein from the Dbt soluble nuclear extract for the 0.5 nM composite PD-HD oligonucleotide indicated multiple distinct high molecular weight shifts (A), whereas single shift was observed for HD motifs (B). Minimal shifts barely reaching our detection limit were observed with PD DNA (C) and control 601 DNA that does not contain motifs of interest to PAX3::FOXO1 (D), indicating possible weak non-specific binding in (C) and (D). These non-specific shifts are denoted with asterisks. Total protein concentrations (mg/mL) of induced Dbt nuclear extracts used for each reaction is indicated above each well. (**E**) Quantification of the EMSAs corresponding to 15 ug of total protein from induced soluble nuclear extracts with 0.5 nM DNA shown in (A-D), indicates PAX3::FOXO1’s preferential binding to composite PD-HD motif. Averages of triplicates are plotted with standard deviation. The composite PD-HD motif showed statistical significance when analyzed with two-way ANOVA.

We examined the specificity of our EMSA system with Western Blotting of EMSA (WEMSA), and confirmed that PAX3::FOXO1 is indeed responsible for and present within one of the observed shifts on the composite PD-HD EMSAs (**Supplementary Figure S3A-D**). Even though we observed a high intensity shift with the HD motif, we did not observe a band on the WEMSA corresponding to the shift. We also noted that with HD, PD and the control WEMSAs there was a significant amount of unreacted PAX3::FOXO1 detected in the wells. We further developed validation studies including supershift DNA-EMSAs (supershift assays) to examine if inclusion of an antibody targeting the PAX3::FOXO1 C-terminal FOXO1 region could augment or disrupt DNA-EMSA shifts (**Supplementary Figure S3E-H**). Our antibody targeting PAX3::FOXO1 has been validated biochemically (33), at the genome-scale for chromatin immunoprecipitation across species (17, 19, 34, 38) and for diagnostic use in clinical FP-RMS immunohistochemistry (45). Observations from supershift DNA-EMSAs for composite PD-HD DNA revealed further mechanistic insights. One of the observed shifts moved further up on the gel matrix, revealing that the C-terminal of the fusion is available only in one of the complexes for the antibody to bind (**Supplementary Figure S3E**). Furthermore, the low molecular weight band appeared lower with reduced intensity, eluding the disruption of complex formation by adding the antibody. These supershifts observed for the PD-HD supershift EMSA reciprocated the patterns observed in WEMSAs confirming that PAX3::FOXO1 is present and responsible for equilibrium binding of the composite PD-HD motif in accessible DNA regions. In the assay with HD, (**Supplementary Figure S3F**) we were surprised to note the lack of supershifting mirroring the WEMSA observations, indicating either that the C-terminus of the fusion is occluded or that the shifted complex results from a TF other than PAX3::FOXO1. For both PD (**Supplementary Figure S3G**) and the control DNA (**Supplementary Figure S3H**) we did not observe notable supershifting at the detection limit.

### PAX3::FOXO1 interacts with nucleosomes independent of the embedded binding motif

Given the sensitivity, robustness, and flexibility of our EMSA system, we were intrigued to use this approach to measure nucleosome engagement (see **Figure 1**). There are biophysical studies that reveal a diversity of TF mechanisms of engagement to DNA within the nucleosome (4, 6, 50–53). While our evidence with DNA-EMSAs supports and confirms the affinity for PAX3::FOXO1 with accessible DNA (27, 43), we sought to investigate the epigenetic mechanisms preceding the generation of these nucleosome-depleted regions (NDRs) by PAX3::FOXO1 (24, 26), which we observed in our PAX3::FOXO1 IP-LCMS nucleosome spike-in experiments (**Figure 1B and C**). We additionally hypothesized that PAX3::FOXO1 has an intrinsic capacity to engage nucleosomes, based on our cell fractionation data wherein we find PAX3::FOXO1 in both the soluble nucleoplasm and the insoluble or sonication-resistant closed chromatin fractions (26) (**Supplementary Figure S1B**), and that this capacity underlies its ability to rewire the epigenetic state of the cell during sarcomagenesis (24, 25, 34, 54, 55).

Our nucleosome labeling strategy, with a Cy3 fluorophore attached to the DNA at the 5’ end opposite to the binding site, while the Cy5 fluorophore was on the core H2A histone on the octamer, allowed us to effectively track the intact nucleosome bound to the TF in an EMSA (35, 46). We first tested the soluble nuclear extracts from control parental Dbt cells, and found that these extracts lacked measurable binding to the four nucleosome preparations (**Supplementary Figure S4B-E**). As anticipated, the composite PD-HD nucleosomes showed strong shifts in the nucleosome-EMSAs with extracts from induced iP3F cells, indicating PAX3::FOXO1-nucleosome engagement (**Figure 3A**). We then compared PD-HD nucleosome engagement of our PAX3::FOXO1 induced soluble nuclear fraction nucleosome-EMSA with a purified full length PAX3::FOXO1 (**Figure 3B**, right panel). Interestingly, we observed two distinct high molecular weight shifts for the purified form of the PAX3::FOXO1. We predicted that the tags (N-terminal His6 and MBP and C-terminal His12) may have caused these shifts to be high molecular weight. In contrast, the native PTMs (**Figure 6A,B)** on PAX3::FOXO1 from the inducible system may also have facilitated the deeper migration of PAX3::FOXO1 shifts with the nuclear extracts. Overall, the charge to molecular weight difference between the native PAX3::FOXO1 from the nuclear extract and the purified PAX3::FOXO1 with the tags seems to contribute to the observed distinct shifts (**Figure 3A,B**).

**Figure 3.**
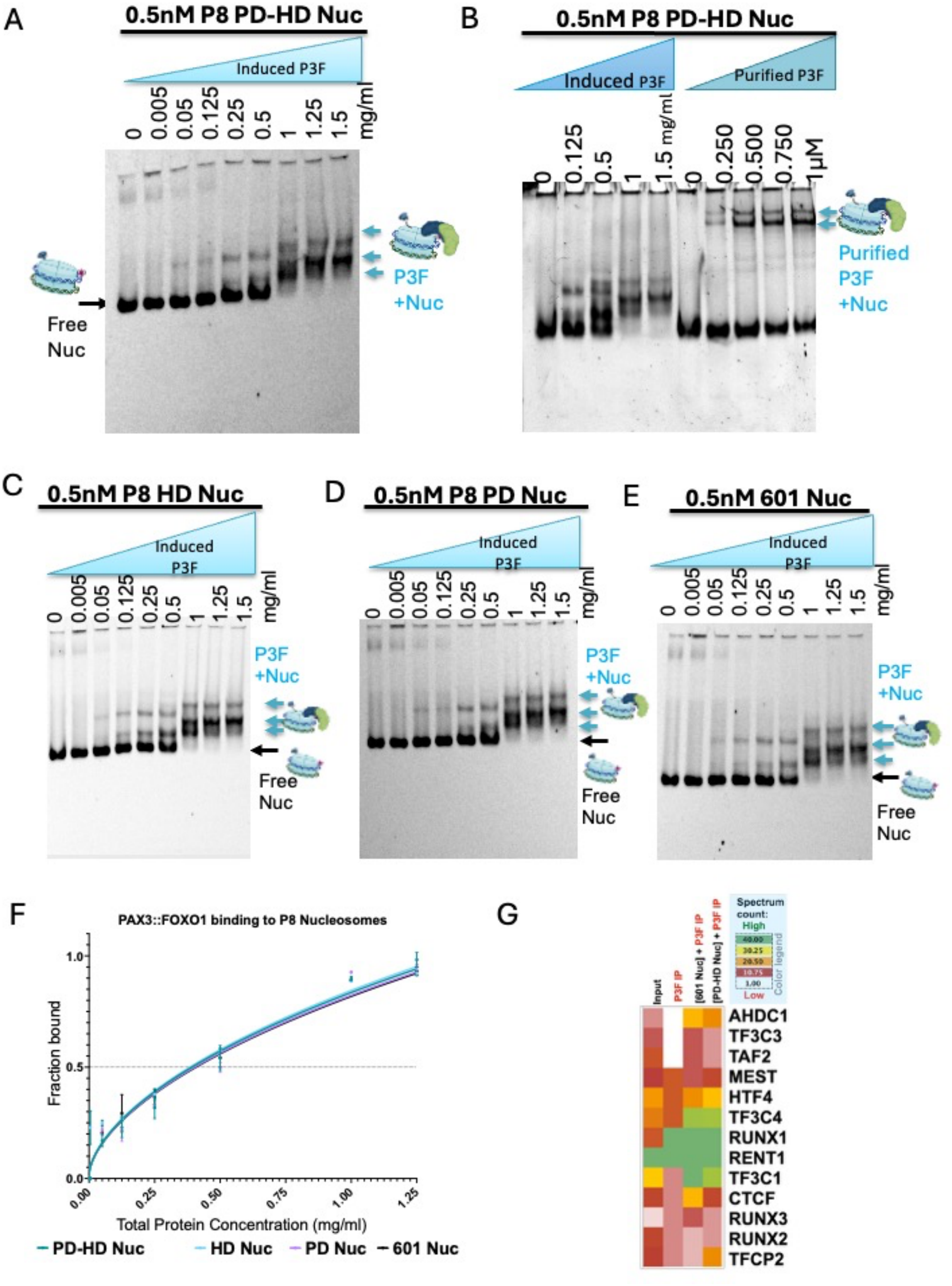
PAX3::FOXO1 binds to synthetic mononucleosomes containing different DNA motifs. Nucleosome-EMSA images corresponding to 15 µg of total protein harvested from induced soluble nuclear extracts with 0.5 nM respective P8 mononucleosomes **(A,C-E)**. Total protein concentrations (mg/mL) of induced Dbt nuclear extracts used for each reaction is indicated above each well. Migration of free mononucleosomes is annotated with a black arrow while the shifts resulting from PAX3::FOXO1-nucleosome binding are indicated in blue arrows with corresponding graphics on the right. **(A)** P8 composite PD-HD nucleosomes showed shifts in the EMSA indicating PAX3::FOXO1 nucleosomal engagement. Purified PAX3::FOXO1 concentration (nM) is indicated above the wells on the right panel. **(B)** Side by side comparison of EMSA with the PD-HD nucleosomes with the titration of induced Dbt system versus the purified full length P3F. EMSA experiments using the Dbt system with **(C)** Homeodomain (HD), **(D)** and Paired domain (PD) containing nucleosomes showed similar binding trends as the composite PD-HD nucleosomes. **(E)** 601 control nucleosomes that do not contain the DNA motifs of interest also showed binding to PAX3::FOXO1. **(F)** Quantification of the EMSA corresponding to (B-E) indicating PAX3::FOXO1 engages in nucleosome motifs non-specifically. Averages of triplicates are plotted with standard deviation. There was no measurable statistical significance among nucleosomes when analyzed with two-way ANOVA. The apparent affinities of PAX3::FOXO1 with DNA are comparable with affinities with nucleosomes, establishing pioneer activity of PAX3::FOXO1. **(G)** Heatmap of cooperative transcription factors and transcription machinery related proteins that are enriched in our coIP LC-MS/MS data. Color code for spectrum count is indicated on the top right corner. Samples are input soluble nuclear faction (input), P3F coIP (P3F IP-LCMS), PD-HD nucleosome spiked in CoIP ([PD-HD Nuc] + P3F IP-LCMS) and the 601 nucleosome spiked in CoIPs ([601 nuc] +P3F IP-LCMS).

Subsequently, our nucleosome-EMSAs containing HD nucleosomes (**Figure 3C**) and PD nucleosomes (**Figure 3D**) showed similar trends to inducible PAX3::FOXO1’s PD-HD nucleosome engagement. Unexpectedly we observed that the 601 control nucleosomes that do not contain the motifs of interest also showed measurable binding to PAX3::FOXO1 (**Figure 3E**). These observed shifts with 601 nucleosomes may allude to PAX3::FOXO1’s ability to engage core histones. As validation to the observed results from nucleosome-EMSAs, we compared antibody supershift assays across the set of mononucleosomes (**Supplementary Figure S5A-D**). We found that while supershifts were evident, we could not discern a strong preference for the motifs embedded within the nucleosomes based on supershift patterns alone (**Supplementary Figure S5A-D**) mirroring nucleosome-EMSA results. Previous studies have revealed that in monomeric wild-type FOXO1, both the C-terminus and N-terminus are required for the opening of chromatin (26). Furthermore, the C-terminus of FOXO1 can interact directly with histones, specifically with core histones H3 and H4. Thus, it is possible that PAX3::FOXO1 can engage nucleosomes through sequence-specific and sequence-independent mechanisms, engaging the nucleosome disc surface as well as exposed DNA motifs. To complement our supershift strategy and to confirm that we could amplify the 601-DNA with sequence-specific primers in PAX3::FOXO1 we designed pulldown-qPCR reactions (**Supplementary Figure S5E**). During this assay, we isolated the PAX3::FOXO1 from the soluble nuclear fraction using Protein A beads and the FOXO1 antibody and then facilitated complex formation with the mononucleosomes. We utilized several controls, such as nucleosomes-only pulldown and an antibody-only pulldown (**Supplementary Figure S5F**). We also included DNA-only (**Supplementary Figure S5F**) and nucleosome-only (**Supplementary Figure S5F**) positive controls. We confirmed that there is a high DNA amplification of the pulldown reaction containing the PD-HD mononucleosomes, indicating that PAX3::FOXO1 specifically engages with mononucleosomes.

To investigate this issue further in the context of the nucleosome spike-in proteomics studies of PAX3::FOXO1 (**Figure 1**), we sought to define patterns of co-associated TFs present with PAX3::FOXO1 at the nucleosome interface that may be present in our nucleosomes EMSAs (**Figure 3A-E**). We observed clear recurrent patterns suggesting TF’s that are co-associated with PAX3::FOXO1 during nucleosome targeting (**Figure 3G**), including in the context of the 601 nucleosome engagement. Among these TFs, we noted with interest HTF4/TCF12, a bHLH factor associated with MYOD1 (47), RUNX1,2,3 as RUNX2 is a known interactor (48), and CTCF as a key regulator of 3D chromatin architectural domains (27, 49–51). Additional proteomics hits emerged that provide links between PAX3::FOXO1 and RNA Pol II and RNA Pol III transcription regulation, including TAF2 (part of TFIID and RNA Pol II function) and TF3C1,3,4 (part of TFIIIC and RNA Pol III function). Together, we observe that PAX3::FOXO1-nucleosome interactions may provide key scaffolding platforms for TF networks that engage in key steps during pioneering. Future work will be important to further dissect and elucidate these mechanisms of cooperativity.

Even though we can only establish relative affinity of PAX3::FOXO1 concentrations from the soluble nuclear fractions that we standardized across experiments, we can directly compare the relative affinities across the DNA and nucleosomal contexts (**Figure 3F**). We were intrigued that in these comparisons of free DNA (**Figure 2A-D**) with nucleosomes (**Figure 3A,C-E**), PAX3::FOXO1 shows equivalent or higher relative affinity towards the nucleosomes, consistent with pioneer function. We reasoned that the development of another system to investigate conformational changes within the nucleosomes would be important to provide context for the nucleosome-EMSA, supershift-EMSA, and pulldown binding affinities we observed.

### PAX3::FOXO1, unlike Cbf1, engages nucleosomes independent of nucleosome unwrapping

We redesigned our mononucleosomes in a way that the Cy3 label is attached to the 5’ end that is adjacent to the binding site so that a change in nucleosome unwrapping or nucleosome position results in a reduction in FRET (**Figure 4A**). We confirmed high FRET efficiency in our reconstituted mononucleosomes through in-gel FRET activity assays (**Supplementary Figure S4A,** right most panel), revealing efficient energy transfer with our new strategy. Our initial attempts to perform ensemble FRET experiments where nucleosomes are in solution with soluble nuclear extracts had high background signal, high statistical noise, and high variability across measurements. Specifically, data extraction and fitting produced high variability and values incompatible with the (ratio)_A_ method (52, 53). We therefore used an in-gel FRET-coupled EMSA approach separating bound nucleosomes from much of the cell extract to improve the signal to noise.

**Figure 4.**
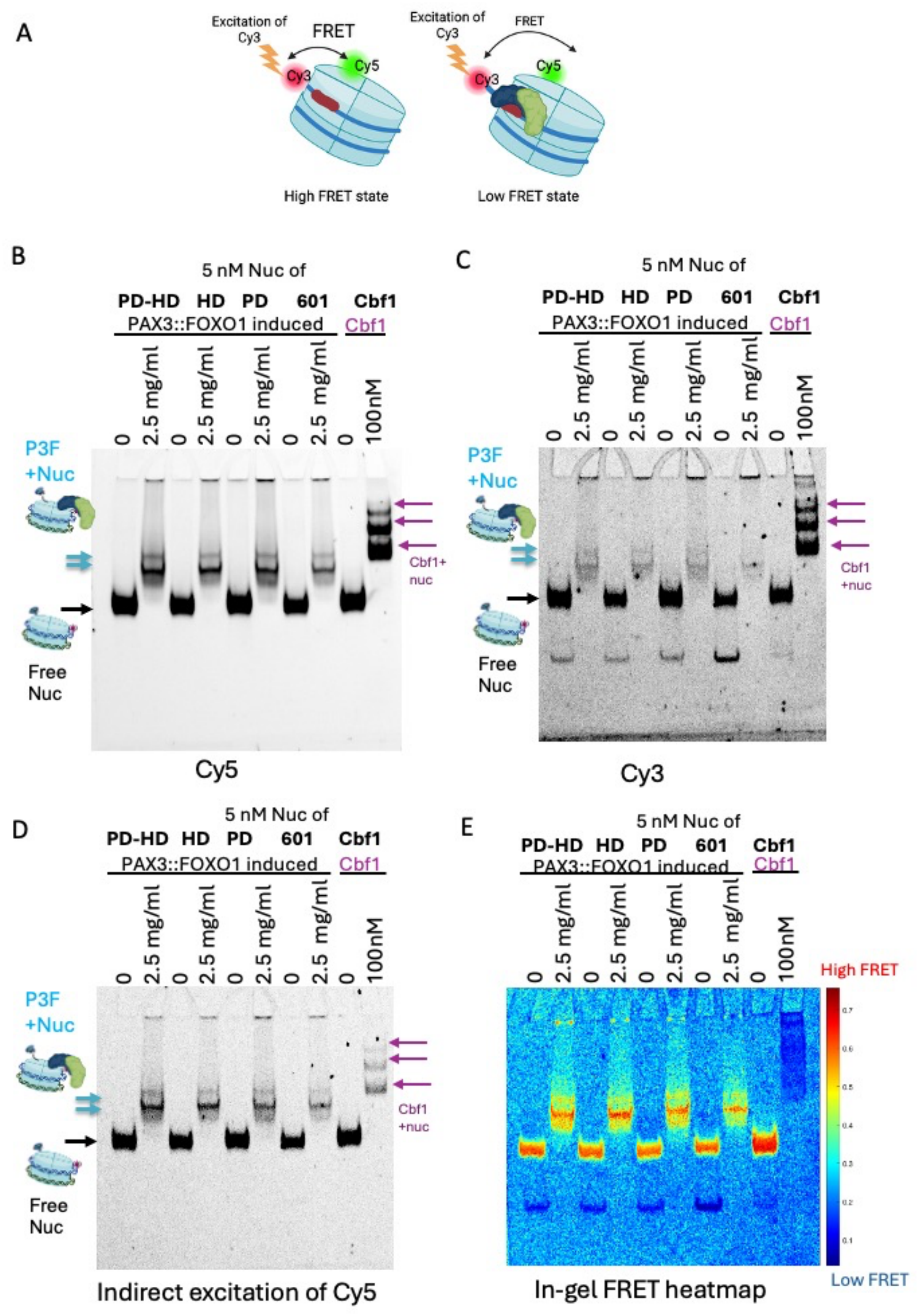
PAX3::FOXO1-nucleosome engagement compared to Cbf1. **(A)** Schematic representation of FRET states of a nucleosome. (Left) High FRET state indicating high probability of indirect excitation of the Cy5 acceptor through a Cy3 donor when the nucleosome is wrapped due to close donor-acceptor proximity. (Right) Low FRET state is anticipated if PAX3::FOXO1 pulls DNA away at the P8 position for DNA binding and Cy5 excitation by Cy3 is reduced due to the longer distance. Total protein concentrations (mg/mL) of induced Dbt nuclear extracts used for each reaction is indicated above each well in (B-E). **(B)** Image with Cy5 signals for EMSAs conducted with 5 nM P8 composite PD-HD nucleosome, P8 HD nucleosome, P8 PD nucleosome, and control 601 nucleosomes with and without nuclear extracts. The yeast pioneer factor Cbf1 was used as a control in the last two lanes as validation. Subtle non-quantifiable differences between the nucleosomal engagement are evident in the side by side comparison. **(C)** Direct excitation of Cy3 corresponding to the EMSA image in (B) shows PAX3::FOXO1 engagement of nucleosomes. Overlaying of Cy3 fluorescence with Cy5 direct excitation fluorescence in each observed shift indicates that there is no nucleosome eviction upon PAX3::FOXO1 binding to each of the nucleosomes. Similarly, Cbf1 binding to nucleosomes also does not cause nucleosome eviction. **(D)** Indirect excitation of Cy5 corresponds to the EMSA in (B). In comparison to Cbf1-nucleosome conformational changes, PAX3::FOXO1 does not cause substantial nucleosome unwrapping (lanes 2,4,6,8 compared to lanes 1,3,5,7) indicating distinct mechanisms of action between PAX3::FOXO1 and Cbf1 for altering the DNA-nucleosome interface. Cbf1 (lanes 9,10) reduces the FRET indicating this DNA peeling mechanism. **(E)** Corresponding heatmap for FRET efficiency generated using (B) and (D).

We reasoned that if PAX3::FOXO1 traps nucleosomes in partially unwrapped or repositioned states, energy transfer efficiency would be reduced through this conformational change (**Figure 4A**). We further normalized the signal on the gels by using the direct excitation Cy3 donor (**Figure 4C**) and compared to the direct Cy5 fluorescence (**Figure 4B**). Processed in-gel FRET heatmaps (**Figure 4E, Supplementary Figures S6B-E**) indicated that for all the mononucleosomes tested in our series with exposure to PAX3::FOXO1, there were no significant changes in average FRET efficiency for nucleosome-shifted bands. For internal comparative controls with a known pioneer, we generated nucleosomes with a Cbf1 binding site at the same location of the PAX3::FOXO1 binding sites and determined the in-gel FRET of these mononucleosomes with the yeast transcription factor Cbf1. Cbf1 binds to its site at this location in the DNA entry-exit DNA region of the nucleosome and traps nucleosomes in partially unwrapped states (30, 54). Reduced energy transfer was observed for the in-gel FRET of Cbf1, reflecting this mechanism (**Figure 4E** last two lanes**, Supplementary Figure S6A**). This demonstrates that the in-gel FRET assay is sensitive to the reduction in FRET induced by a TF trapping the nucleosome in an unwrapped state. Our WEMSA analysis further pinpointed that PAX3::FOXO1 is contained within the in-gel FRET shifted complex (**Supplementary Figure 6F-I**). These results indicate that while PAX3::FOXO1 targets its binding site within nucleosomes, it does not trap the nucleosome in a partially unwrapped state.

### PAX3::FOXO1 shows similar nucleosome engagement across cell models

We were curious how the DNA and nucleosomal binding of PAX3::FOXO1 in our inducible Dbt myoblast model compared with steady-state RMS cell models. We developed studies in FP-RMS cell lines RH4 (**Supplementary Figure S7A**) and RH30 (**Supplementary Figure S8A**) that constitutively express PAX3::FOXO1 as well as a fusion negative RMS model, SMS-CTR (**Supplementary Figure S9A**) for comparison. We first compared the DNA-EMSAs across FP-RMS cell models. For RH4 and RH30 we observed multiple high molecular weight shifts with the composite PD-HD oligonucleotide (**Supplementary Figure S7B and S8B**). These shifts were comparable to the shifts we observed with the Dbt iP3F nuclear extracts when inducing PAX3::FOXO1 (**Figure 2A**). Further, our DNA-EMSAs with the HD oligonucleotide produced a single high molecular weight shift with RH4 and RH30 (**Supplementary Figure S7C and S8C**) similarly to the Dbt iP3F system (**Figure 2B**). In a parallel sense, the relatively decreased molecular recognition of the PD oligonucleotide by the inducible PAX3::FOXO1 in the Dbt iP3F model (**Figure 2C**) is also mirrored in the constitutive RH4 and RH30 models (**Supplementary Figure S7D and S8D**). Across all systems with our DNA-EMSAs, the 601 control DNA did not induce well-defined molecular weight shifts (**Supplementary Figure S7E and S8E**). We further validated our findings with supershift-EMSAs. In both RH4 (**Supplementary Figure S7F**) and RH30 (**Supplementary Figure S8F**), addition of C-terminal FOXO1 specific antibody disrupted one of the shifts observed with PD-HD DNA binding while the other shift showed a slowly migrating high molecular weight band indicating antibody-PAX3::FOXO1 and DNA complex formation. We did not observe any supershifting in the 601 DNA template (**Supplementary Figure S7G and S8G**) as expected. Overall, these findings confirmed PAX3::FOXO1’s preferential engagement with the PD-HD motif and possible C-terminal domain involvement in this DNA binding reflected across FP-RMS cell lines.

Our previous studies have indicated that SMS-CTR contains the monomeric wild-type FOXO1 (**Supplementary Figure S9A**) whereas no PAX3::FOXO1 fusion is present (19). Since the C-terminal region of FOXO1 has been shown to directly engage core histones (26), we wanted to examine this issue by comparing Dbt iP3F nuclear extract binding to nucleosomes relative to SMS-CTR. The FP-RMS cell lines RH4 and RH30 had nucleosome-EMSA shifts that corresponded to the shifts in our inducible PAX3::FOXO1 system (**Figures 5A-D**) for the four mononucleosome preparations tested. However, the fusion-negative SMS-CTR model had diffuse, non-discrete, band shifts that were lower in intensity and also lower in molecular weight (**Figure 5A-D**, right two lanes). Nuclear extracts harvested from SMS-CTR cells and titrated with PD-HD nucleosomes (**Supplementary Figure S9B**) further confirmed this shifting pattern indicating low affinity of FOXO1 possibly corresponding to C-terminal interaction with the core histones in the nucleosomes. We also noted that the expression levels of PAX3::FOXO1 expression levels corresponding to doxycycline levels used in the Dbt iP3F systems are lower in comparison to the constitutively expressing FP-RMS models. Therefore, the shift intensities were more subtle in the Dbt iP3F model, while the shift patterns corresponding to PAX3::FOXO1 engagement are consistent with the RMS models. We interpret these data to represent a general consistency across PAX3::FOXO1-expressing FP-RMS models, and while FOXO1 may contribute to some non-specific nucleosome engagement, the PAX3 DNA-binding domain appears critical for the molecular recognition patterns we observe.

**Figure 5.**
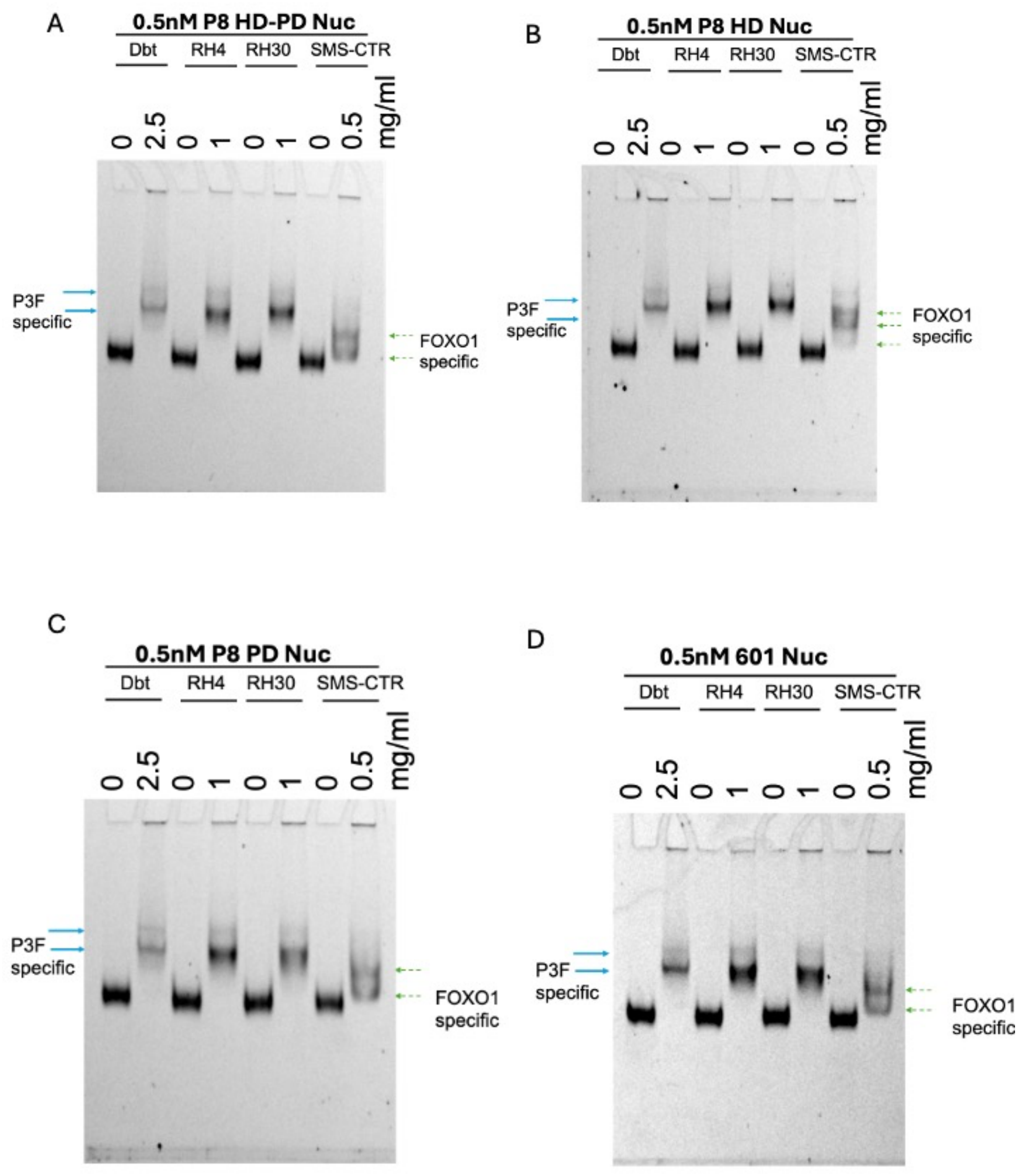
Evidence for PAX3::FOXO1 nucleosome engagement across cell models. Nucleosome-EMSAs of 0.5 nM **(A)** PD-HD composite nucleosomes, **(B)** HD nucleosomes, **(C)** PD nucleosomes and **(D)** 601 nucleosomes for induced Dbt, RH4, RH30 and SMS-CTR nuclear extracts. Corresponding concentrations of nuclear extracts (mg/mL) are indicated at the top of each panel. The blue solid arrows indicate PAX3::FOXO1 specific interactions whereas possible direct histone interactions are shown in green dotted arrows. RH4 and RH30 showed comparable binding modes to our inducible Dbt system indicating PAX3::FOXO1’s ability to engage chromatin similarly across fusion positive cell models.

### PAX3::FOXO1 is regulated epigenetically by post translational modifications

We used our CoIP LC/MS-MS data set to investigate the PTMs present on PAX3::FOXO1. We identified 22 phosphorylations occurring across PAX3::FOXO1 (**Figure 6A,B**). Some phosphorylations identified in PAX3 WT such as S201, S205 and S209 were preserved in the fusion (55, 56). Phosphorylations such as T497 (T317 in FOXO1 WT), S499 (S319 in FOXO1 WT), S502 (S322 in FOXO1 WT), S505 (S325 in FOXO1 WT) and S509 (S329 in FOXO1 WT) that have been previously identified in FOXO1 WT are also preserved in PAX3::FOXO1 (57, 58). Interestingly, we identified S222, T224, T225 and T227, which are located in the homeodomain region of PAX3::FOXO1, are also phosphorylated. We anticipate that these phosphorylation events may have a functional impact on DNA binding via the homeodomain and warrant further investigation.

**Figure 6.**
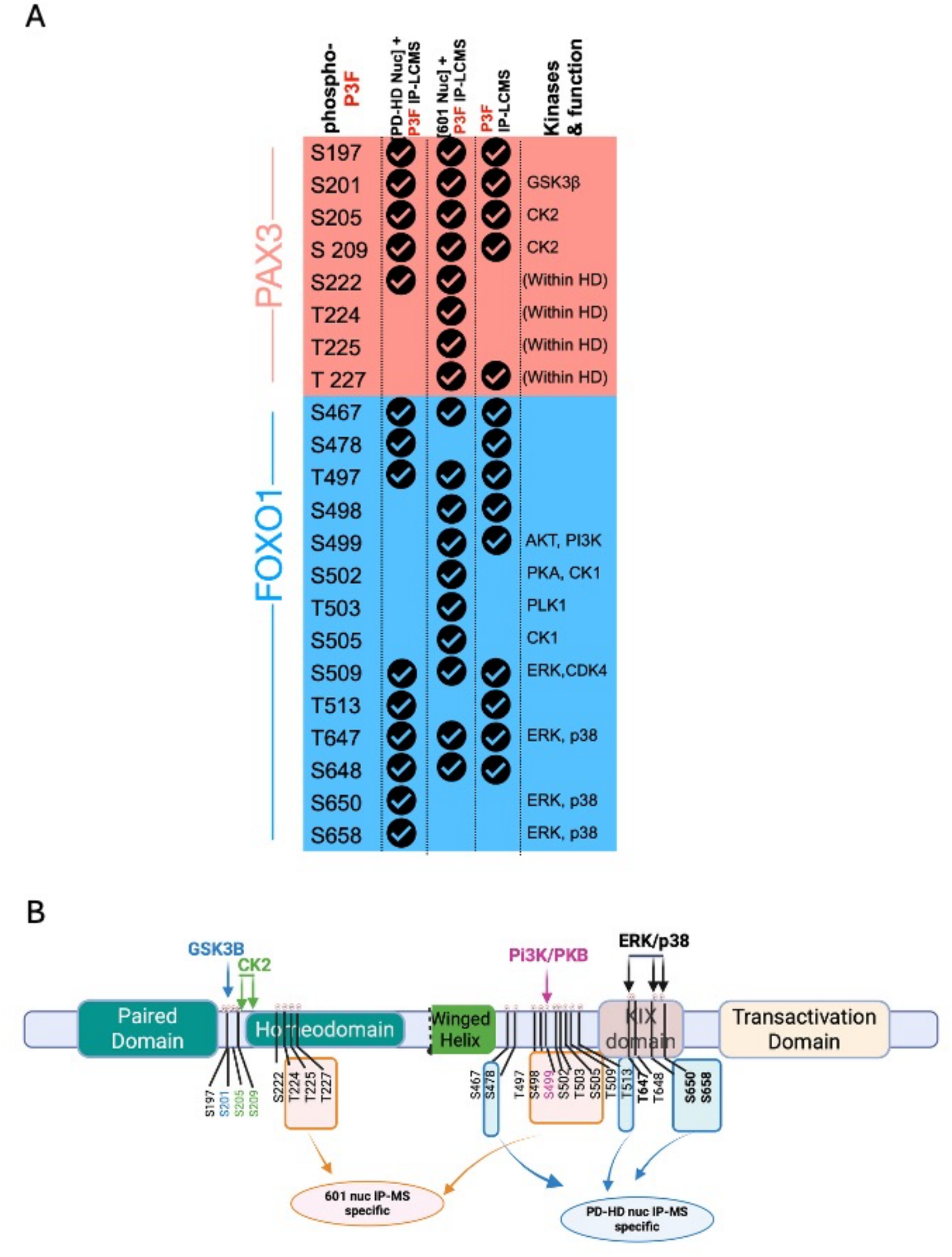
PAX3::FOXO1 chromatin engagement is regulated by PTMs on PAX3::FOXO1. **(A)** Phosphorylations identified in PAX3::FOXO1 and their enrichment in each CoIP sample. Kinases responsible for each phosphorylation are listed on the right most column. Samples included are P3F coIP (P3F IP-LCMS), PD-HD nucleosome spiked in CoIP ([PD-HD Nuc] + P3F IP-LCMS) and the 601 nucleosome spiked in CoIPs ([601 nuc] + P3F IP-LCMS) **(B)** Schematic mapping of each of the phosphorylation to the domains on PAX3::FOXO1. Respective kinases in matching colors are denoted on the top of the schematic. Phosphorylations T224, T224, T227, S498, S499, S502, T503 and S505 are enriched only in 601 nucleosome spiked-in CoIP whereas S478, T513, S650 and S658 are found only in PD-HD nucleosome spiked-in CoIP suggesting a role of some PTMs in dictating the specificity of PAX3::FOXO1 chromatin engagement

We identified epigenetic patterns of nucleosome engagement logic through these post translational modifications. We observed that T224, T225, T227, S498, S499, S502, S503 and S505 phosphorylations are only present in the 601 nucleosome Co-IP LC/MS-MS data (**Figure 6A,B**). Surprisingly, S478, T513, S650 and S658 are present only in PD-HD nucleosome Co-IP LC/MS-MS datasets (**Figure 6A,B**). These data indicate potential epigenetic regulation of PAX3::FOXO1-nucleosome engagement through these PTMs, while further work will be necessary to mechanistically understand how these patterns of selectivity may be occurring. One possibility would be a phosphorylation “switch” at the homeodomain whereby local electrostatic changes may alter PAX3::FOXO1’s ability to engage certain DNA sequences containing this binding motif at the nucleosome interface. We also note that there are known kinases responsible for many of the phosphorylation events we observe (59). We anticipate that our data will provide motivation for future mechanistic work that targets these patterns of PTMs as vulnerabilities to switch patterns of selectivity for nucleosome engagement in FP-RMS, enabling next generation precision therapies.

## DISCUSSION

Key exemplars in the FOXA-family of TFs have been known to bind to their *cis*-regulatory elements prior to chromatin activation (60, 61). However, the generalizability of these mechanisms to TFs within the FOXO-family initially remained less clearly defined. Extension of this conceptual framework from development where FOXA- and GATA-family TFs regulate key steps in chromatin opening (14, 62) to cancers with TF-chimeras occurring in fusion-driven tumors (63), has provided exciting opportunities to connect mechanistic epigenetics with unmet medical needs. Major advances in genomics and structural biophysics have enabled new mechanistic insights in understanding pioneering, and we are now seeing a renaissance in this area within the epigenetics and cancer research communities (6, 14, 21, 30, 52, 54). Integration of mechanistic information from genome scale studies with nucleosome reconstitution approaches provides a framework to directly and iteratively investigate TF/DNA-motif targeting preferences.

In our previous studies, we observed that PAX3::FOXO1 binds its high complexity composite PD-HD DNA motif across the genome, within a variety of local chromatin environments and domains (19, 27). Our studies with PAX3::FOXO1 at the genome scale are reminiscent of PAX3’s recognition of closed chromatin (21, 25, 64). However, the synthetic biophysical recapitulation of these genome-scale experiments with PAX3::FOXO1 has remained largely obscure prior to our studies herein. This work reveals initial mechanistic steps in how PAX-fusion TFs can reprogram the epigenome.

Our approach to use fractionated nuclear extracts is generalizable to other oncogenic fusion TFs and will be particularly impactful given the difficulty in their purification and stability due to intrinsically disordered regions. We hypothesized that PTMs within PAX3::FOXO1 may alter stability or molecular recognition, and we have examined each of these areas in this study through iterative development of nuclear-extract based EMSAs with nucleosomes containing PD-HD motif sequences based on our prior PAX3::FOXO1 genomewide mapping data (19, 41), purification of the fusion for validation EMSAs, and elucidation of phospho-PTMs that are preserved in our nucleosome proteomics system. Thus, we predict that our nucleosome proteomics, in-gel FRET, and EMSA validation systems will be important for concurrent examination of chromatin engagement mechanisms of oncogenic fusion pioneer factors.

We have directly examined PAX3::FOXO1’s affinity for the PD-HD motif, relative to HD and PD DNA motifs, to provide a molecular framework for tumor initiation mechanisms. We find evidence across systems for PAX3::FOXO1’s direct and preferential engagement to higher complexity PD-HD motifs when positioned within free DNA. However, when we examine these target DNA motifs within the nucleosome context, relative affinities for PAX3::FOXO1 appear to be more uniform. This uniformity may relate to a subset of PTMs present on PAX3::FOXO1, which may tune its nucleosome engagement functions. Additionally, factors within PAX3::FOXO1’s interactome may function with PTMs or through separate mechanisms, contributing to the properties of nucleosome engagement. These findings thereby indicate that the transcription factor logic can be driven by a coregulatory network of cooperative factors based on the local chromatin environment. Alternatively, interactions formed between PAX3::FOXO1 and the other surfaces on the nucleosome (such as the histone octamer core including the histone tails and the acidic patch) might be engaged during PAX3::FOXO1’s motif target search and contribute to this uniformity. Future studies examining the roles of linker DNA elements and histone PTMs within nucleosomes may reveal additional regulatory factors.

There is evidence of pioneer TFs working together to interact with transcription machinery either directly (65) or through chromatin remodelers (66). Therefore, our interactome data that enriched TFIID (TAF2) and TFIIIC (TF3C1,3,4) provide a link between PAX3::FOXO1 and RNA Pol II and RNA Pol III, indicating that PAX3::FOXO1 may function by helping to recruit components of the transcription preinitiation complex. While the central framework motivating our study has been to examine the molecular biophysics of pioneering function in fusion-driven RMS, we were intrigued that the pioneering function of PAX3::FOXO1, for which we have found evidence from genomic accessibility patterns and epigenome binding data (26), is also measurable biophysically. Using in-gel FRET-coupled EMSA, we are able to assess the impact of PAX3::FOXO1 on nucleosome stability. Cbf1’s effects on nucleosome unwrapping appear to be pronounced compared to PAX3::FOXO1. Further work will be necessary to provide increased mechanistic precision and structural context for these results.

The molecular and chromatin regulatory consequences of each of these modes of interactions warrant further investigation. For instance, as other models and genomics experiments have already alluded (24), the low complexity interactions such as those involving the HD motif can act as modes of recognition in closed chromatin regions while the interactions formed through PD-HD high complexity regions contribute to stable binding that leads to subsequent accessibility changes. PAX3::FOXO1’s preferential binding to the PD-HD motif within free DNA indicates that the PAX3::FOXO1 binds to accessible DNA through this motif.

We note one of the limitations of our studies is that we have essentially uncoupled PAX3::FOXO1 activity from ATP-dependent chromatin remodeling machinery by virtue of the lack of essential co-factors for remodeling reactions to occur under our experimental EMSA, nucleosome proteomics, and in-gel FRET conditions. We also note that attaining higher precision structural information on the central determinants and conformational changes occurring during PAX3::FOXO1’s nucleosome engagement would be critical for linking our new insights to a more directly translatable therapeutics development context. However, the multiple phosphorylation sites we have uncovered on PAX3::FOXO1 are likely related to important targets and metabolic vulnerabilities in RMS. Taken together, we find evidence at the biochemical and biophysical levels for PAX3::FOXO1’s pioneering function, and new evidence for PAX3::FOXO1’s epigenetic functions, which include nucleosome engagement without substantial unwrapping. Further work will be essential for defining precise conformational changes occurring during catalytic pioneering cycles, roles of intrinsically disordered regions and cooperative TFs, and for clarifying the relationship of ATP-dependent chromatin remodeling and regulatory kinases in these processes.

## DATA AVAILABILITY

Gel images and western blots can be found in the source data file. The mass spectrometry proteomics data of our CoIP LC-MS/MS experiments supporting the findings in Figures 1B,C, Figure 2G and Figure 5 have been deposited to the ProteomeXchange via the PRIDE database with the dataset identifier (PXD088450) and Project DOI: 10.6019/PXD088450.

## ACKNOWLEDGEMENTS

We thank Dr. Yuan He and Pat Visanpattanasin and all members of the Stanton, Poirier and Tu labs for helpful discussions related to this conceptual framework. We thank Dr. Peter Houghton for providing the RMS cell lines used in Figure 4 (RH4, RH30). Special thanks to the NCH and OSU epigenetics community for discussions related to chromatin regulatory mechanisms. Our sincere gratitude for the staff of the OSU MSP facility, specifically Dr. Liwen Zhang and Dr. Brian Fries for their help in processing our proteomics samples and data acquisition.

