## Supplementary Data for "Mechanistic evidence of nucleosome engagement in fusion-positive rhabdomyosarcoma"

### Supplementary Figure S1. Nuclear extract based EMSAs and spike-in proteomics provide insights into PAX3::FOXO1 chromatin engagement.

A

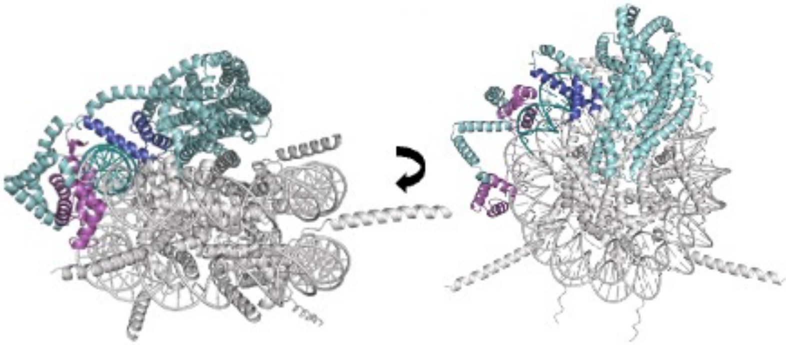

B

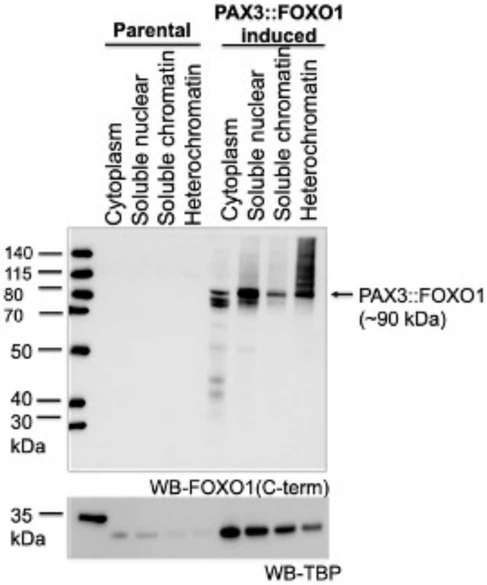


C

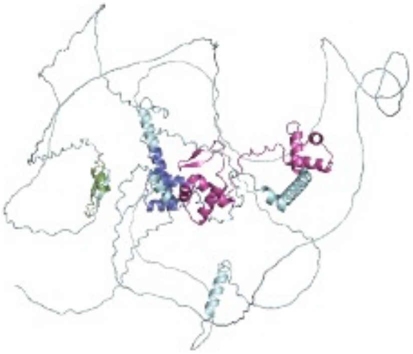

D

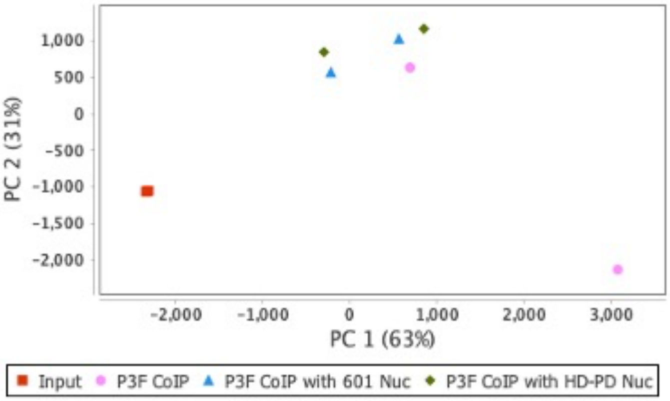


E

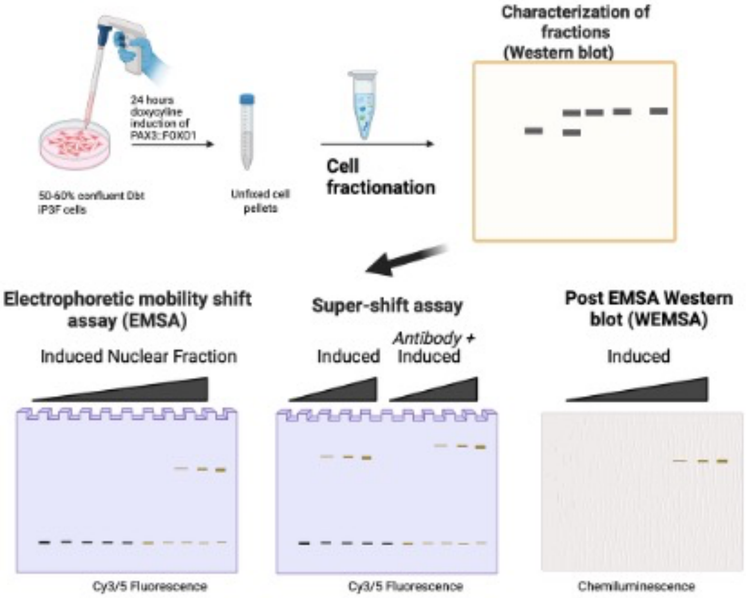

**Supplementary Figure S1. Nuclear extract based EMSAs and spike-in proteomics provide insights into PAX3::FOXO1 chromatin engagement (A)** AlphaFold model of full length PAX3::FOXO1. Paired domain of PAX3::FOXO1 is colored pink, homeodomain in blue and the rest of the PAX3::FOXO1 in cyan. Most of the PAX3::FOXO1 showed highly unstructured loop regions except for the paired domain, homeodomain, and the winged helix domain (**B**) PAX3::FOXO1 with a P3 composite PD-HD nucleosome. The paired domain of PAX3::FOXO1 is colored pink, homeodomain in blue while the rest of the PAX3::FOXO1 is colored cyan and the nucleosome in grey. **(C)** Western blot of parental and PAX3::FOXO1 induced Dbt nuclear fractions, with anti-FOXO1 (PAX3::FOXO1) staining. Soluble nuclear fraction has the highest PAX3::FOXO1 in soluble form and is used in EMSAs. TBP is shown as the loading control. **(D)** PCA plots showing the input samples clustering separately from the CoIP and nucleosome spiked-in samples. Input soluble nuclear fraction (input) is shown in red squares. P3F coIP (P3F CoIP) in pink rounds, PD-HD nucleosome spiked in CoIP ( P3F CoIP with PD-HD Nuc) in green diamonds and lastly the 601 nucleosome spiked in CoIPs (P3F CoIP with 601 Nuc) in blue triangle. (**E**) Schematic representation of the workflow, to harvest cellular extracts, analyze them, and deploy them in our downstream electrophoretic mobility shift assays (EMSAs), Supershifts and WEMSAs for mechanism studies.

### Supplementary Figure S2. PAX3::FOXO1 DNA binding favors HD-PD composite motif.

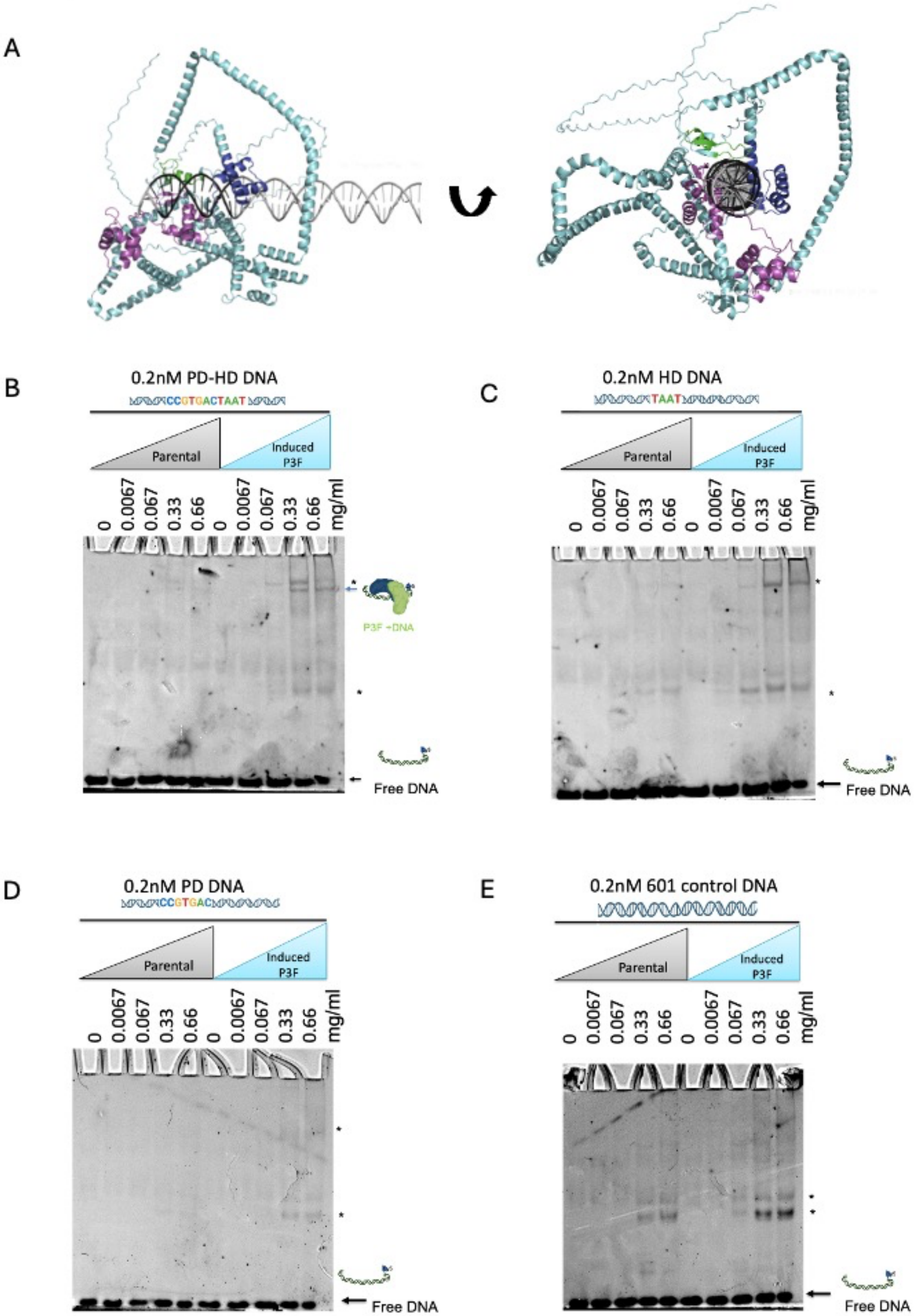

**Supplementary Figure S2. PAX3::FOXO1 DNA binding favors PD-HD composite motifs. (A)** AlphaFold model of PAX3::FOXO1 fusion bound to PD-HD DNA. Paired domain of PAX3::FOXO1 is colored pink, homeodomain in blue, partial winged helix domain in green and the rest of the PAX3::FOXO1 in cyan. DNA is shown in grey emphasizing the PD-HD motif in black. (**B-D**) Shown are electrophoretic mobility shift assays (EMSAs) using nuclear extracts from Dbt human myoblasts cells. Total protein concentrations (mg/mL) of induced Dbt nuclear extracts used for each reaction is indicated above each well. The left side of images shows shifts for parental cells, and the right side shows shifts for cells treated with doxycycline for expression of PAX3::FOXO1. All lanes include 0.2 nM oligonucleotides containing **(A)** PD-HD composite motif, **(B)** Homeodomain motif, **(C)** Paired Domain motif, and **(D)** 601 motif. Shifts on induced cells demonstrate higher molecular weight shifts of PAX3::FOXO1 binding to oligonucleotides, indicated by blue arrows with corresponding graphics on the right. Nonspecific shifts are indicated in asterisks on each gel. We did not observe significant shifts in most of the EMSAs with parental nuclear extracts.

### Supplementary Figure S3. DNA recognition by PAX3::FOXO1 is confirmed in PAX3::FOXO1 induced Dbt nuclear fractions.

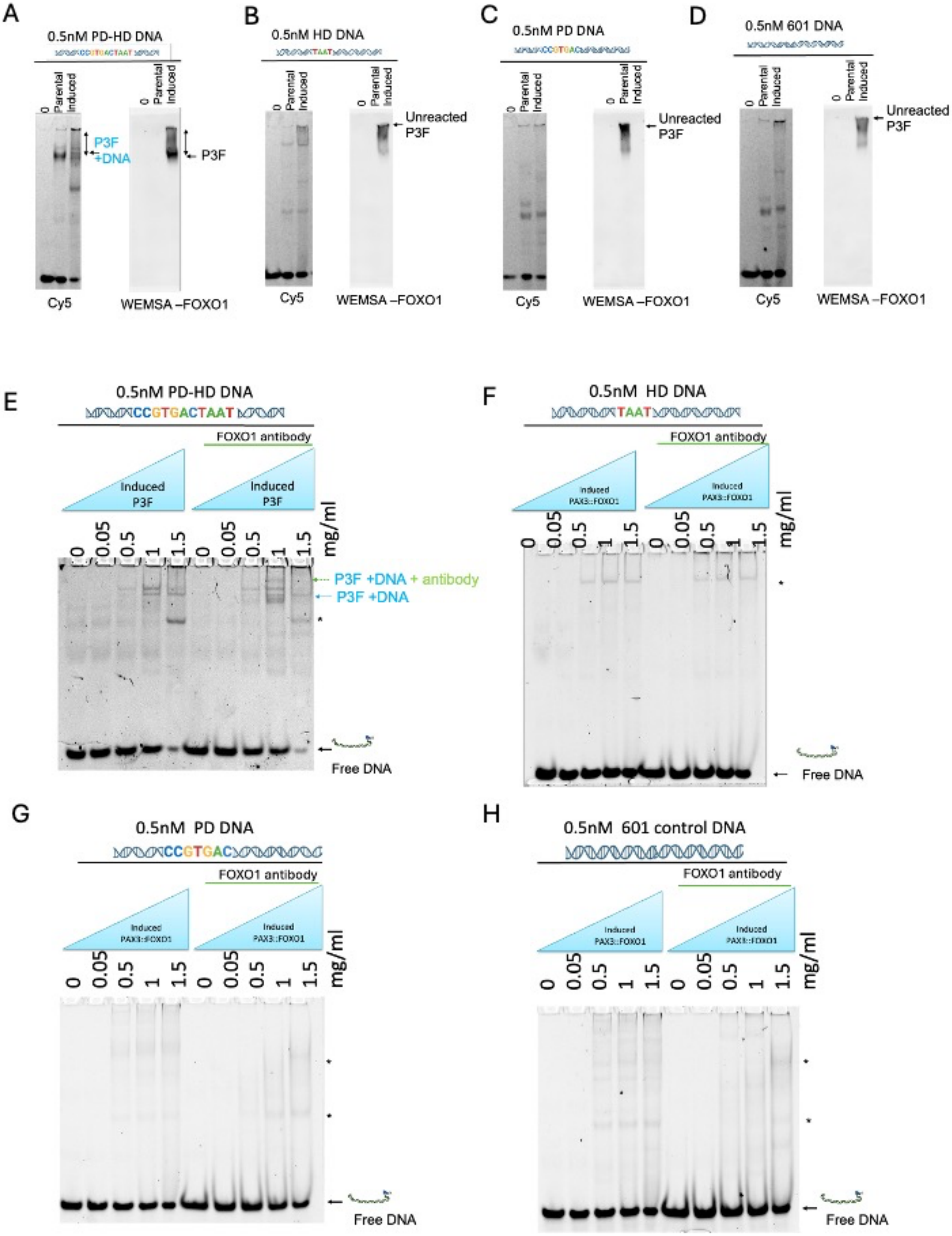

**Supplementary Figure S3. DNA recognition by PAX3::FOXO1 is confirmed in PAX3::FOXO1 induced Dbt nuclear fractions. (A-D)** WEMSAs for **(A)** PD-HD composite motif, **(B)** Homeodomain motif, **(C)** Paired Domain motif, and **(D)** 601 motif, respectively. Each experiment contains a negative control, EMSA with parental Dbt extract and a PAX3::FOXO1 induced Dbt extract. On left panels, the Cy5 image of the EMSA is shown while the corresponding WEMSA probed with FOXO1 antibody C-terminal FOXO1 (PAX3::FOXO1) antibody which is also used in immunohistochemistry of PAX3::FOXO1 in patient tissues on the right panels. On the EMSAs shift corresponding to PAX3::FOXO1 is indicated in blue. Bands corresponding to the PAX3::FOXO1 chemiluminescence signal by probing with C-term FOXO1 antibody are marked either P3F or as unreacted P3F based on the migration pattern. PAX3::FOXO1 only showed a signal on WEMSA for the PD-HD oligonucleotide in (A) indicating its preferential binding to the PD-HD motif on DNA. **(E-H)** Supershift EMSA assays of DNA oligonucleotides with C-terminal FOXO1 antibody. Supershifts are indicated with a green dotted arrow, shifts with blue arrows while non-specific shifts are marked with asterisks. Total protein concentrations (mg/mL) of induced Dbt nuclear extracts used for each reaction is indicated above each well. Respective gel images for **(E)** PD-HD oligonucleotide supershift **(F)** HD oligonucleotide supershift-EMSA, **(G)** PD oligonucleotide Supershift EMSA and **(H)** 601 oligonucleotide supershift-EMSA. Supershifts on (E) showed a further high molecular weight shift of one of the shifts while the other shift reduced in intensity indicating disruption. There is no other shifting observed across F-G. The EMSA-supershifting observed with the composite PD-HD motif (E) affirms PAX3::FOXO1's contribution and preferential binding to the composite DNA motif.

### Supplementary Figure S4. PAX3::FOXO1 binds to synthetic custom nucleosomes containing different DNA motifs.

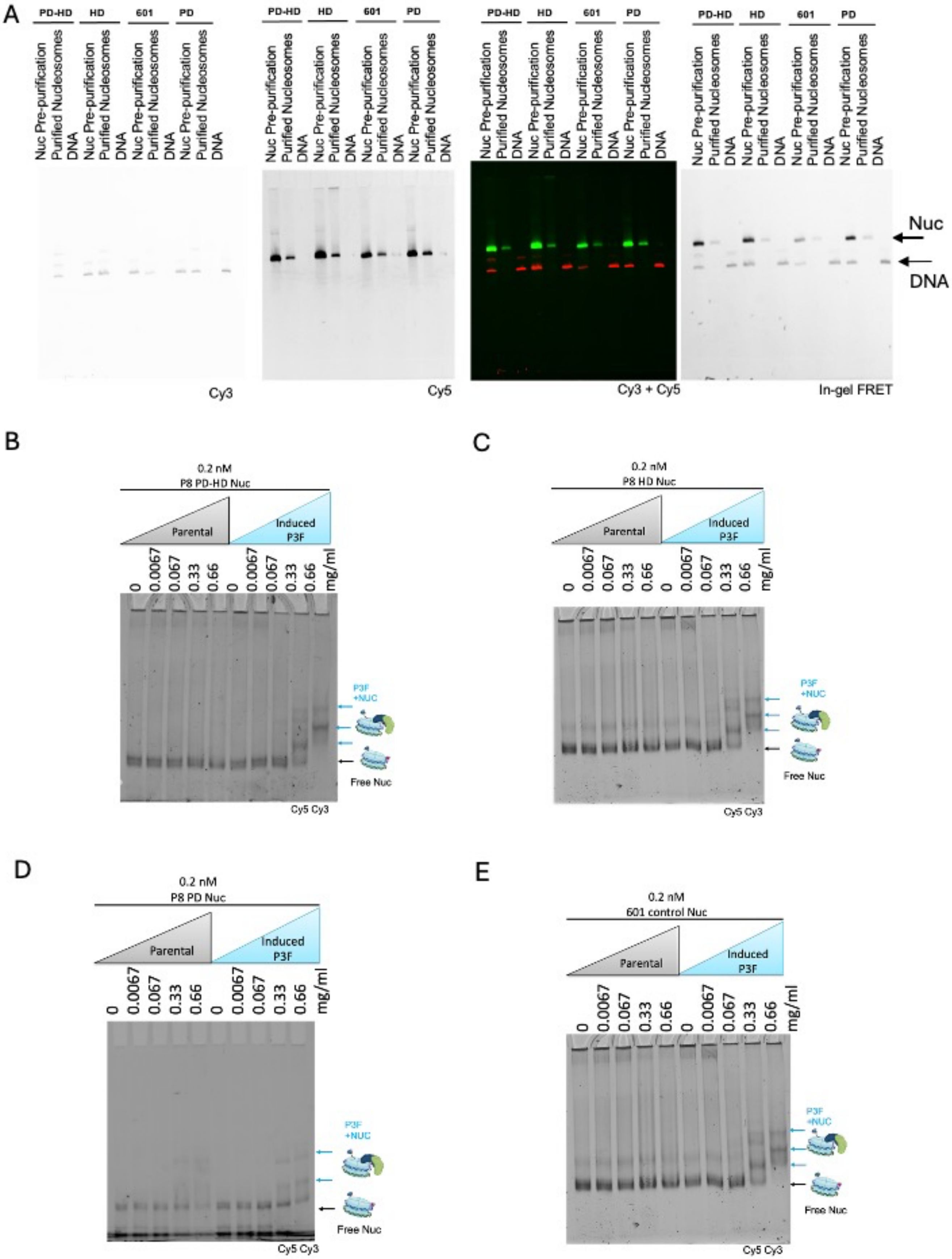

**Supplementary Figure S4. PAX3::FOXO1 binds to synthetic mononucleosomes containing different DNA motifs (A)** From left to right Cy3, Cy5, dual color images of composite Cy3 and Cy5, and in-gel FRET images of FRET nucleosomes following the glycerol gradient centrifugation. For each nucleosome prior to glycerol gradient centrifugation purification (Nuc Pre-purification), nucleosomes after the purification (Purified Nucleosomes) and Cy3 DNA (DNA) used to reconstitute the nucleosomes were included. **(B-E)** Shown are electrophoretic mobility shift assays (EMSAs) using nuclear extracts from Dbt human myoblasts cells. Total protein concentrations (mg/mL) of induced Dbt nuclear extracts used for each reaction is indicated above each well. The left side of the images shows shifts for parental cells, and the right side shows shifts for cells treated with doxycycline for expression of PAX3::FOXO1. All lanes include 0.2 nM of reconstituted nucleosomes associated with **(B)** PD-HD composite motif, **(C)** Homeodomain motif, **(D)** Paired Domain motif, and **(E)** 601 motif. Shifts on induced cells demonstrate higher molecular weight shifts of PAX3::FOXO1 binding to nucleosomes, indicated by blue arrows and respective graphics on the right.

### Supplementary Figure S5. PAX3::FOXO1 binding to synthetic mononucleosomes containing different DNA motifs can be validated.

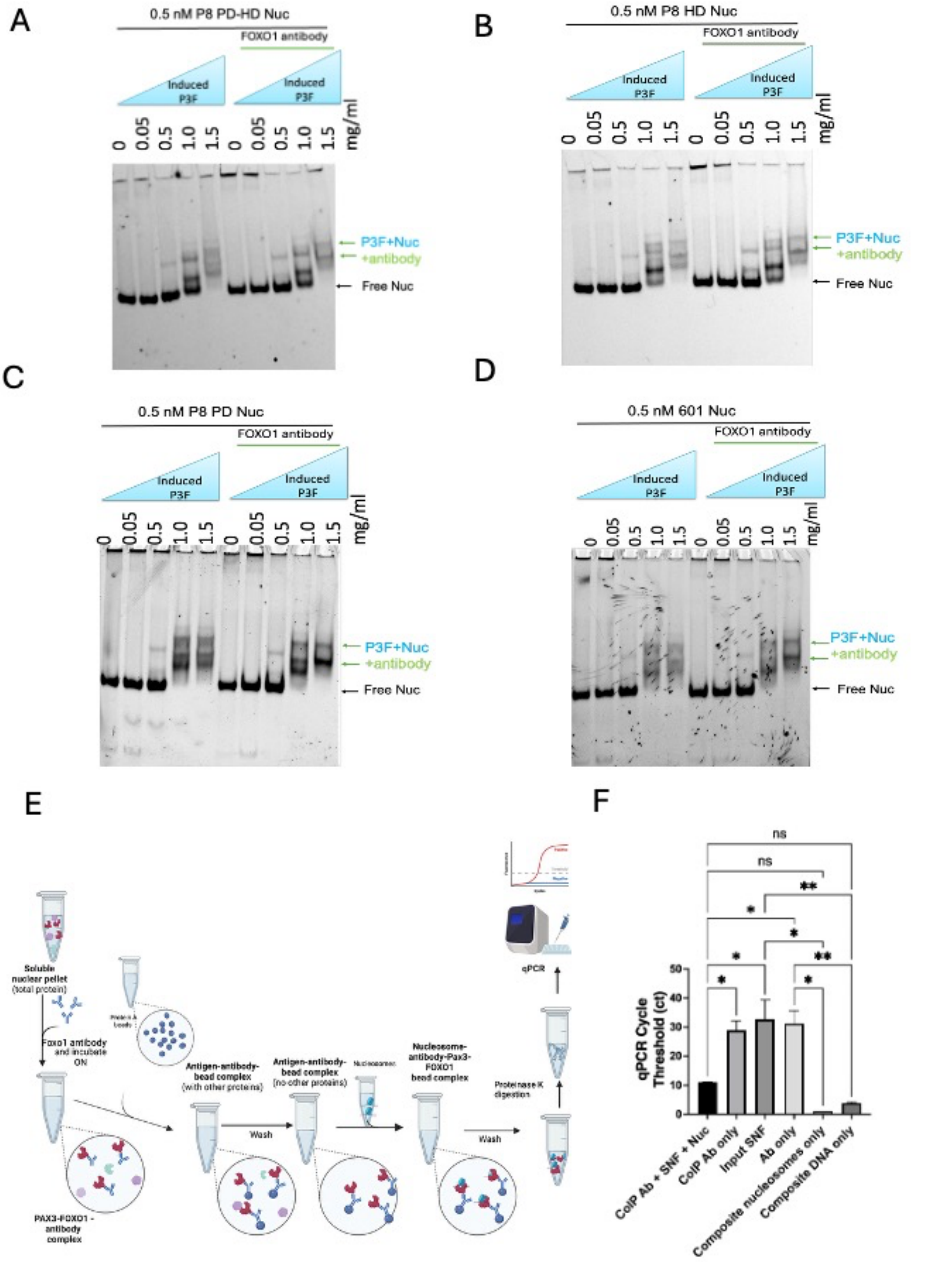

**Supplementary Figure S5. PAX3::FOXO1 binds to synthetic mono nucleosomes containing different DNA motif (A-D)** Supershift EMSA assays of nucleosomes with C-terminal FOXO1 (PAX3::FOXO1) antibody. Supershifts are indicated in green arrows. Total protein concentrations (mg/mL) of induced Dbt nuclear extracts used for each reaction is indicated above each well. Supershifting observed with **(A)** the composite PD-HD motif affirms PAX3::FOXO1's contribution to binding the nucleosomes, which appears similar across the motif contexts we investigated. Respective gel images for **(B)** HD supershift EMSA, **(C)** PD supershift EMSA and **(D)** 601 supershift EMSA. **(E)** CoIP qPCR work flow to isolate the PAX3::FOXO1 from the soluble nuclear fraction using Protein A beads and the FOXO1 antibody followed by complex formation with the mononucleosomes. DNA is retained and amplified in qPCR using sequence-specific primers in PAX3::FOXO1. **(F)** CoIP qPCR results for each of the nucleosomes. As positive controls DNA oligonucleotides containing motifs of interest only and the PD-HD mononucleosomes were used and antibody only as a negative control. Two-way ANOVA was conducted among duplicate experiments. Enrichment of motif-specific DNA from each of the CoIP experiments with the soluble nuclear fraction indicated that PAX3::FOXO1 engages with our mononucleosomes. The maximum possible Ct for samples were 30 since each sample was amplified for 30 cycles.

### Supplementary Figure S6. PAX3::FOXO1 minimally unwraps the nucleosomes.

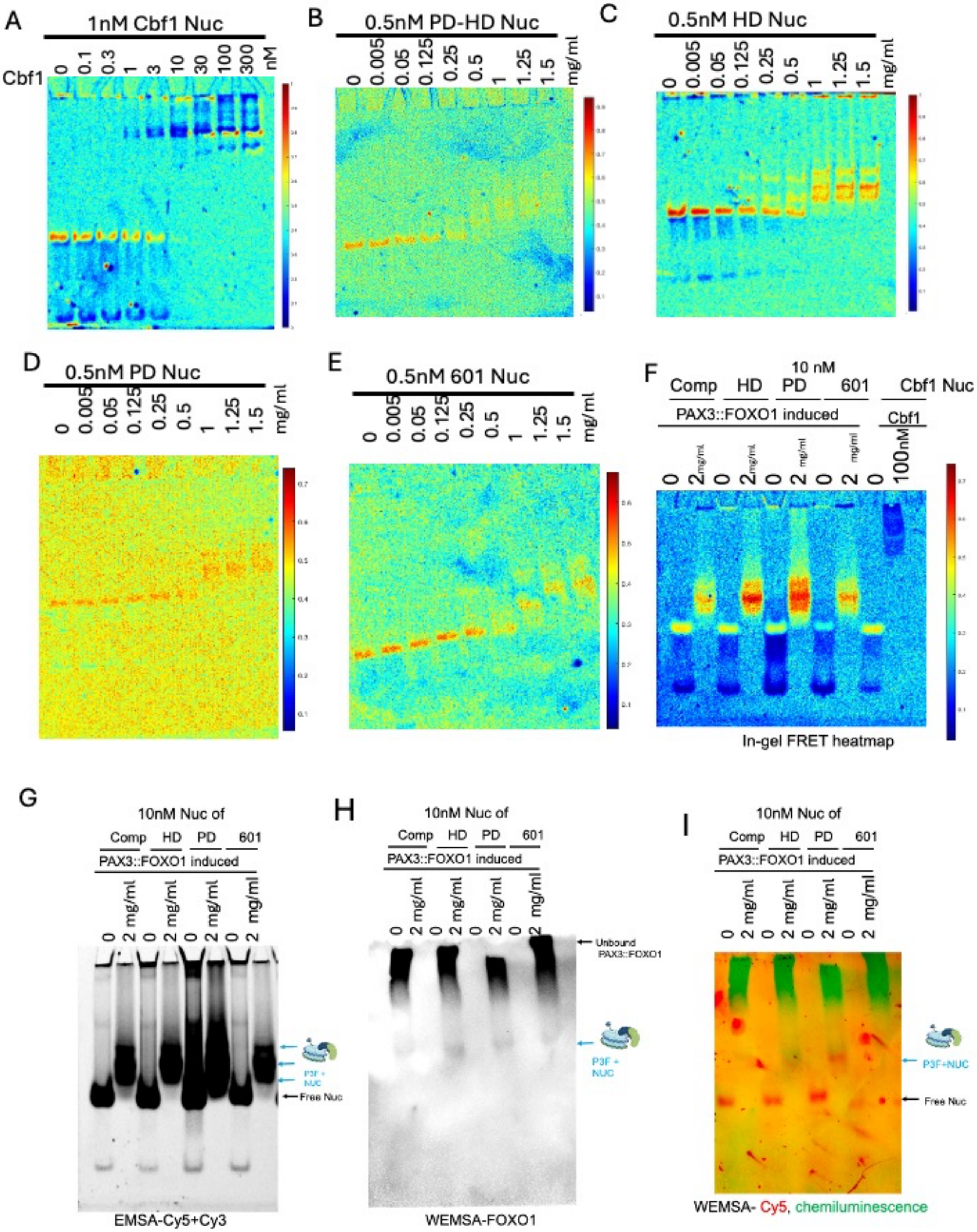

**Supplementary Figure S6. PAX3::FOXO1 minimally unwraps the nucleosomes.** In-gel FRET heatmaps corresponding to **(A)** 1 nM Cbf1 **(B)** 0.5 nM P8 PD-HD composite **(C)** 0.5 nM P8 HD **(D)** 0.5 nM P8 PD and **(E)** 0.5 nM 601 nucleosomes titrated with 250 ng/ul doxycycline induced Dbt soluble nuclear extracts. Total protein concentrations (mg/mL) of induced Dbt nuclear extracts used for each reaction (B-I) along with purified Cbf1 concentrations (nM) is indicated (A, F) above each well. The heatmap legend is shown for each figure designating the spectrum of color. Red indicates high FRET while blue denotes a FRET efficiency. (**F**) In-gel FRET heatmap comparison of 10 nM P8 PD-HD, HD, PD, 601 control and the P8 Cbf1 linkerless nucleosomes with and without the corresponding nuclear extract or purified CBF1 protein, Corresponding (**G**) Cy5 and Cy3 signal, **(H)** chemiluminescence signal for PAX3::FOXO1 on a WEMSA for the heatmap in (I). Faint shifts corresponding to PAX3::FOXO1 are specifically identified on the western blot and denoted in blue arrow, indicating PAX3::FOXO1 indeed corresponds to observed nucleosomal engagement in each nucleosome. **(I)** Overlaid images of chemiluminescence in (G) indicated by green with retaining Cy5 fluorescence on H2B nucleosomes in red. The shifts corresponding to PAX3::FOXO1 were further affirmed by this observation. Free nucleosomes, PAX3::FOXO1 bound nucleosomes and the unreacted PAX3::FOXO1 are denoted in (G),(H) and (I).

### Supplementary Figure S7. Evidence for PAX3::FOXO1 DNA binding in RH4.

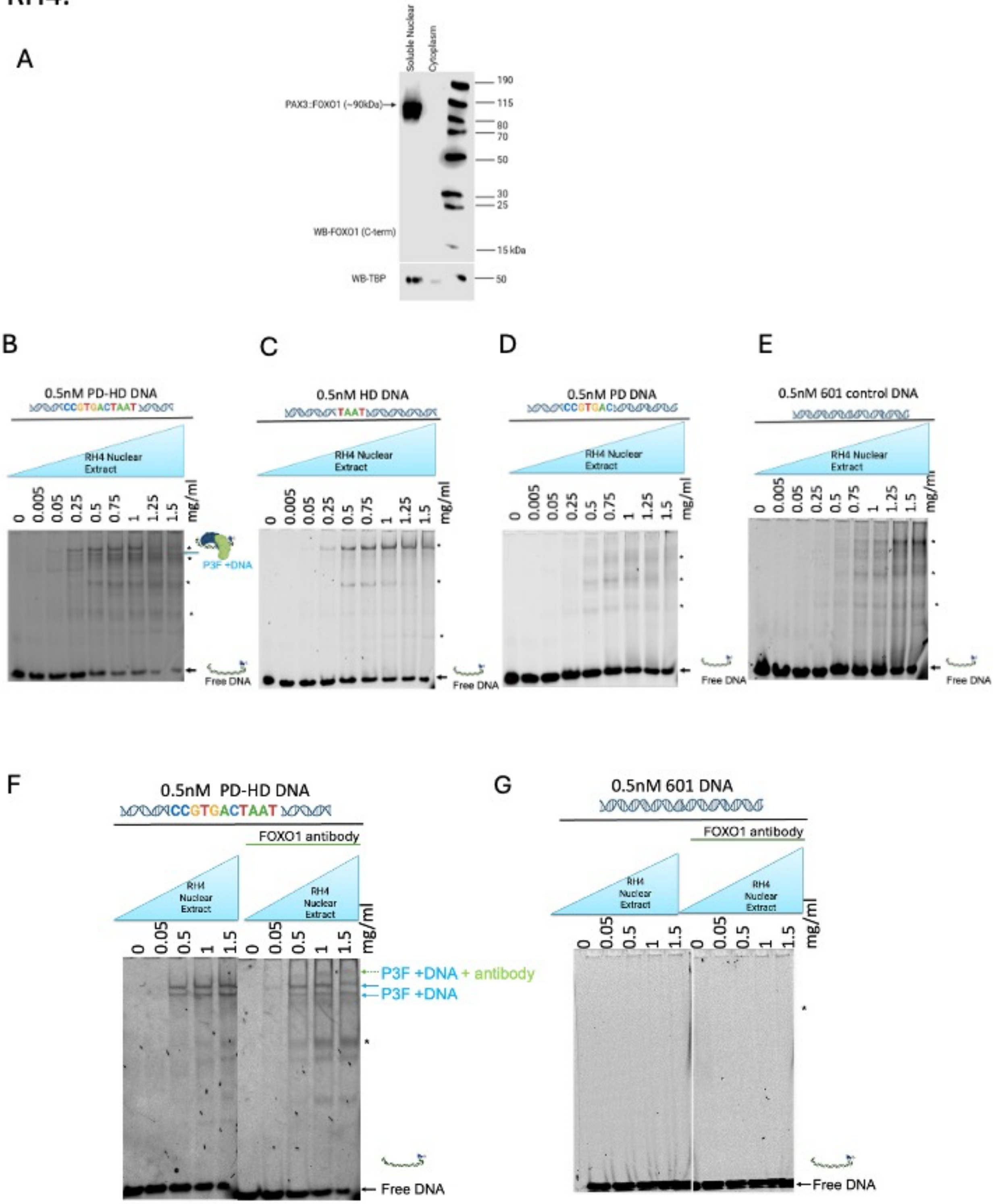

**Supplementary Figure S7. Evidence for PAX::FOXO1 DNA binding in RH4. (A)** Western blots are shown for the presence of PAX3::FOXO1 within the cytoplasmic and soluble nuclear fractions extracted from RH4 cells. The procedure utilized antibodies corresponding to the C-terminal FOXO1 epitope preserved on the PAX3::FOXO1 fusion, and TBP as a control. The soluble nuclear fraction contains higher amounts of soluble PAX3::FOXO1, relative to cytoplasmic fractions, and was used for the EMSAs. **(B-E)** DNA-EMSAs are shown for soluble nuclear extracts from RH4 cells (FP-RMS, expressing PAX3::FOXO1), and the **(B)** composite PD-HD oligonucleotide, **(C)** the HD oligonucleotide, **(D)** the PD oligonucleotide, and **(E)** 601 control oligonucleotide. Supershift-EMSA assay is shown for the **(F)** PD-HD composite motif oligonucleotide combined with nuclear extract from RH4 cells. A higher molecular weight shift is observed when anti-FOXO1 antibodies are present, corresponding to formation of antibody-protein-DNA complexes. The green dashed arrow indicates the position of the complexes. **(G)** Supershift assay is shown for 601 motif oligonucleotides combined with nuclear extract from RH4. No supershift is observed, indicating no formation of antibody-protein-DNA complexes.Total protein concentrations (mg/mL) of RH4 nuclear extracts used for each reaction is indicated above each well. Non-specific shifts are denoted with asterisks.

### Supplementary Figure S8. Evidence for PAX3::FOXO1 DNA binding in RH30.

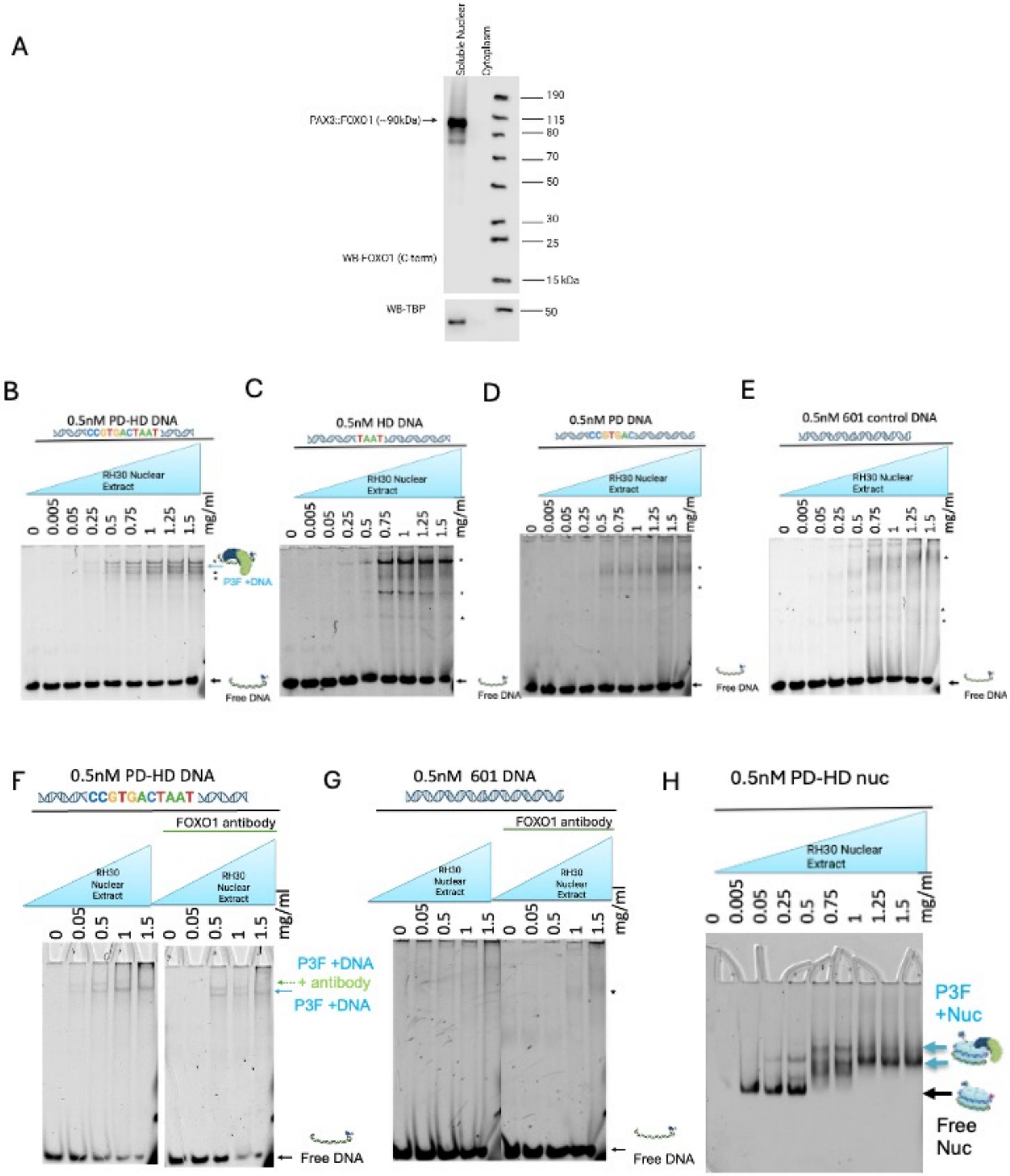

**Supplementary Figure S8. Evidence for PAX::FOXO1 DNA binding in RH30. (A)** Western blots indicating the presence of PAX3::FOXO1 within the cytoplasmic and soluble nuclear fractions resulted by cell fractionation of RH30 cells. The antibodies corresponding to the C-terminal FOXO1 for identification of PAX3::FOXO1 fusion is used while TBP is used as a loading control. The soluble nuclear fraction that contains high amounts of soluble PAX3::FOXO1 was used for the EMSAs. **(B-E)** DNA-EMSAs are shown for **(B)** with the composite PD-HD oligonucleotide, **(C)** the HD oligonucleotide, **(D)** the PD oligonucleotide, and **(E)** 601 control oligonucleotide titrated with soluble nuclear extracts from RH30 cells (constitutively expressing PAX3::FOXO1. Supershift-EMSA assay is shown for the **(F)** PD-HD composite motif oligonucleotide combined with nuclear extract from RH30 cells. A higher molecular weight shift is observed when anti-FOXO1 antibodies are present, corresponding to formation of FOXO1 antibody-PAx3::FOXO1-DNA complexes. The green dashed arrow indicates the position of the complexes. **(G)** Supershift assay is shown for 601 motif oligonucleotides combined with nuclear extract from RH30. No discrete supershift is observed, indicating no formation of antibody-protein-DNA complexes **(H)** Nucleosome-EMSA image is shown for the titration of RH30 nuclear extract with 0.5 nM PD-HD nucleosomes. Strong full shifts are observed at 0.75 mg/mL nuclear extract due to high concentration of PAX3::FOXO1 present in RH30. Total protein concentrations (mg/mL) of RH30 nuclear extracts used for each reaction is indicated above each well. Non-specific shifts are denoted with asterisks

Supplementary Figure S9. SMS-CTR as a control to illustrate the nucleosomal binding through C-terminus of FOXO1.

A

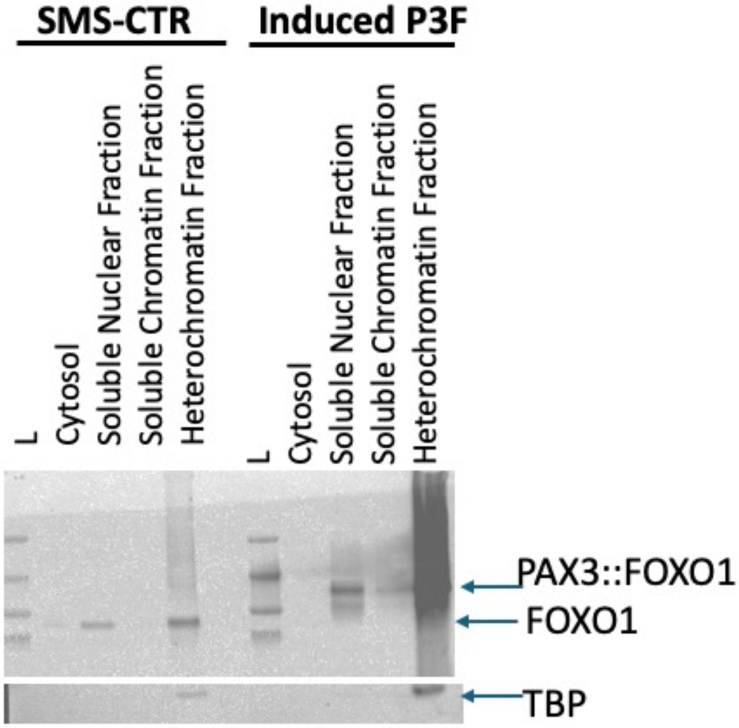


B

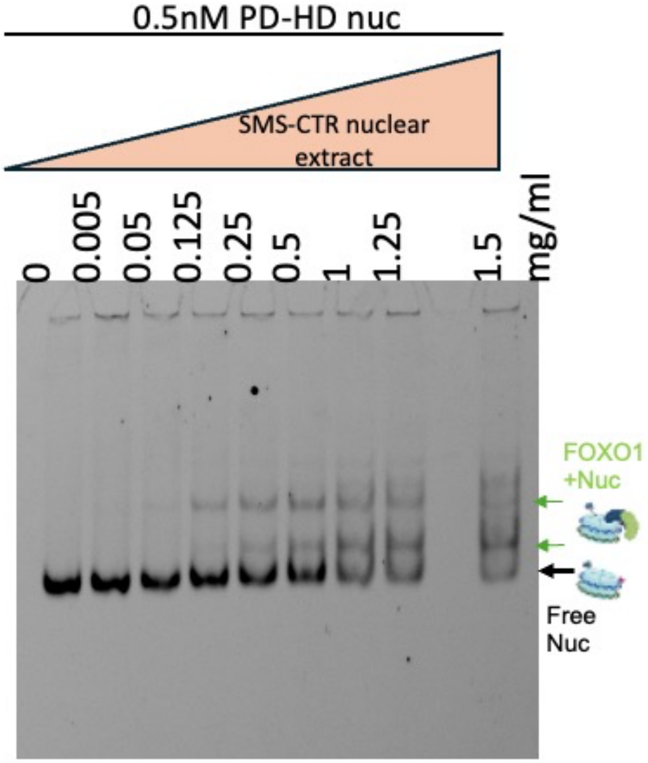

**Supplementary Figure S9. SMS-CTR as a control to illustrate the nucleosomal binding through C-terminus of FOXO1.(A)** Western blots indicating the presence of FOXO1 in the cytoplasmic and heterochromatin resulted by cell fractionation of SMS-CTR on the left panel while PAX3::FOXO1 within the cytoplasmic, soluble nuclear fractions, soluble chromatin and heterochromatin resulted by cell fractionation of Dbt 250 ng/ul 24 hour PAX3::FOXO1 induced cells is shown on the right. The antibodies corresponding to the C-terminal FOXO1 for identification of FOXO1 and PAX3::FOXO1 fusion are used. TBP western blot is used as a loading control. **(B)** Nucleosome-EMSA image is shown for the titration of SMS-CTR nuclear extract with 0.5 nM P8 PD-HD nucleosomes. Non-specific shifts possibly corresponding to C-terminus of FOXO1 interactions with core histones were observed. Total protein concentrations (mg/mL) of SMS-CTR nuclear extracts used for each reaction is indicated above each well.
